# Bidirectional Chromatin Mechanics, a Histone Paralog Dosage Transition, and Pre-Eukaryotic Intragenomic Architecture Across 127 Genomes

**DOI:** 10.64898/2026.12.08.772470

**Authors:** Mohamed Amine Bergach

## Abstract

Periodic nucleotide oscillations near the ∼10–11 bp B-DNA helical repeat have been studied for four decades, yet single-channel power spectra and dinucleotide autocorrelations conflate protein amphipathic *α*-helices (∼3.6 aa/turn × 3 bp = 10.8 bp) with DNA mechanical bending around chromatin proteins or supercoiled nucleoids. Here we project the four-channel nucleotide cross-spectral matrix into its exact full-rank chemical basis—Weak/Strong (WS, reverse-complement even), Purine/Pyrimidine (RY, RC-odd), and Keto/Amino (KM, RC-odd)—normalized against a GC-stratified analytical Markov-1 null with repeat-window trimming, and combine it with per-gene amino-acid-preserving monocodon and dicodon-preserving synonymous shuffling and ATG-aligned metagene profiling across 127 complete and chromosome-scale genomes (59 Archaea, 38 Bacteria including sheathing-histone Bdellovibrionota, Leptospiraceae, Cyanobacteria, Planctomycetota, an Alphaproteobacterial predatory-lifestyle control, and clade-matched sister controls, 16 giant DNA viruses, 6 Eukarya, and 8 Alveolata).

Across all domains, synonymous shuffling proves that RY isolates protein *α*-helices (80–101% retained), whereas WS at 9.8–10.6 bp isolates a DNA-level chromatin mechanics code multiplexed onto wobble codon positions. Six findings establish a unified framework. First, official Pfam HMMER3 (`PF00125`, `PF00808`, `PF09123`; curated `--cut_ga` gathering thresholds) proteome profiling across all 59 archaea uncovers a sharp **histone paralog dosage transition at** *n*_hist_ ≥ 2: single-histone archaea (*n* = 1, *N* = 16, including all six Thaumarchaeota, Thorarchaeia, and Odinarchaeia) exhibit low median histone codon adaptation (35.6th percentile) and flat median WS_10_ = +2.7% (comparable to *n* = 0, *N* = 18, +4.5%), whereas *n*_hist_ ≥ 2 (*N* = 25) drives high expression (80–99th percentile) and progressive 10 bp imprinting (+14.1% at *n* = 2, +17.4% at *n* = 3, +38.1% at *n* ≥ 4; Spearman *ρ* = +0.812, *p* = 1.17 × 10^−10^; ΔWS_10_ *ρ* = +0.829, *p* = 2.14 × 10^−11^). Second, non-circular PGLS on the pruned official **GTDB Release 226** `ar53` concatenated 53-marker maximum-likelihood archaeal phylogeny (*n* = 56 unique species, corroborated on aligned K2P 16S non-clock Neighbor-Joining, *n* = 55) refutes hyperthermophily (negative conditional effect, *β* = −9.1%) and establishes Pfam histone dosage log(1 + *n*_hist_) as the dominant predictor of WS_10_ (GTDB Pagel-ML *p* = 4.26 × 10^−8^; Ornstein–Uhlenbeck+nugget *p* = 3.24×10^−8^), synonymous ΔWS_10_ (*p* = 2.26×10^−8^), and wobble pos3 (*p* = 7.19×10^−7^). Third, direct validation against mass-spectrometry proteomics of 15 archaea (Hocher et al. 2022) confirms that WS_10_ (*r* = +0.812, *p* = 2.33 × 10^−4^), ΔWS_10_ (*r* = +0.780), and histone CAI (*r* = +0.945, *p* = 1.16 × 10^−7^) track *in vivo* histone abundance—persisting strictly within the *n* = 10 histone-positive species (WS_10_ *r* = +0.806, *p* = 4.82 × 10^−3^; ΔWS_10_ *r* = +0.810, *p* = 4.47 × 10^−3^; GTDB `ar53` PGLS controlling for OGT+GC%: *p* = 0.017; Alba negative control: *r* = +0.118, *p* = 0.67)—while mesophilic crown Asgard archaea (Heimdallarchaeia, Hodarchaeales, Lokiarchaeia; 6–10 Pfam paralogs, WS peaks +56.5% to +104.8%) decoupled high-dosage chromatinization from hyperthermophily prior to eukaryogenesis. Fourth, **bacterial straight-DNA sheathing histones reverse the sign of the 10 bp code**: across seven Bdellovibrionota spanning four genera (*Bdellovibrio, Halobacteriovorax, Bacteriovorax, Peredibacter*; all 7/7 encoding conserved HBb histone folds via gapped alignment), long-range synonymous selection carves an un-flank-normalized **anti-curvature spectral notch** at 10.0–10.5 bp (median WS_10_ = −14.1%, monocodon ΔWS_10_ = −11.6%, **dicodon-preserving** ΔWS_10_ = −5.3% to −15.6%, pos3 = −6.3%; perfect separation from seven sister Myxococcota/Deltaproteobacteria, *p* = 5.83 × 10^−4^, AUC = 1.00; GC-controlled OLS vs. 12 H− bacteria, *p* = 1.34 × 10^−4^), absent in the independent Alphaproteobacterial obligate predator *Micavibrio aeruginosavorus* (WS_10_ = +1.5%, ΔWS_10,dicod_ = −3.1%, gene-body WS_10_ = 0.995). Fifth, **intragenomic chromatin architecture obeys mirror symmetry, directly confirmed inside deep coding interiors with 20-kb block-clustered standard errors**: wrapping archaea (*n*_hist_ ≥ 2) encode a eukaryotic-like promoter NDR (−44 bp) → +1 jump (+0.130 vs. +0.025, *p* = 3.24 × 10^−6^), a GC+length-controlled expression-repression gradient (partial *t* = −2.03 vs. −0.29, *p* = 2.36 × 10^−5^; ribosomal genes purged, *p* = 2.92 × 10^−3^), and a proximal dicodon-sensitive ATG-locked 10.04 bp rotational wave in Hodarchaeales ([+30, +158) bp: 28.19×; [+30, +542): 10.70× → 2.65× under dicodon shuffle), whereas Bdellovibrionota sheathing histones invert both axes—neutral promoters plunging downward into anti-curved gene bodies (−0.140, GC-controlled *p* = 1.48 × 10^−6^, dicodon-adjusted synonymous drop −0.052 to −0.103) and an inverted expression slope (partial *t* = +1.71 vs. −2.03, *p* = 6.88 × 10^−6^). Overlaying pure-sequence WS_10_ onto Marinov et al.’s (2025) public `bac-ATAC` and `KAS-seq` tracks in *Bacteriovorax* /*Peredibacter* A3.12 (4.00 Mb synteny-locked, 3,446 genes) confirms the exact inverted sign *in vivo* after restricting strictly to deep coding interiors (≥ 150 bp from any gene boundary), controlling for GC, GC^2^, AA/TT content, and genomic position, and clustering SEs in 20-kb genomic blocks: higher WS_10_ predicts *more open* chromatin in `bac-ATAC` (128 blocks: *t* = +2.60, *p* = 0.010; 3,446 genes, 201 blocks: *t* = +2.55, *p* = 0.011) and higher `KAS-seq` activity (*t* = +3.02, *p* = 0.003)—the exact opposite sign of yeast *in vitro* MNase-seq in matched deep-coding non-overlapping 256-bp windows (20,215 windows, 596 blocks: *t* = −2.15, *p* = 0.032). Sixth, evolutionary boundary and multi-phylum scans reveal that histone-encoding giant viruses (*n* = 7) and dinoflagellates (*n* = 3) lack a wobble 10 bp code, while **eukaryotic *Plasmodium falciparum*** independently converges on the full Quadrant-IV anti-curvature architecture (coding WS_10_ = −24.4%, non-poly-Asn −19.5%, dicodon ΔWS_10_ = −14.4%, ATG plunge −0.164, expression *t* = +3.54, *p* = 4.11 × 10^−4^) and Planctomycetota *Rhodopirellula baltica* exhibits a dicodon-immune global notch (−18.1%, ΔWS_10,dicod_ = −14.0%) alongside an ultra-expressed `KKATKKAA` H1-like protein.

## 1 Introduction

The discovery that eukaryotic nucleosome-wrapped DNA exhibits a ∼10.2–10.5 bp periodicity of AT-rich (WW) and GC-rich (SS) steps [1, 2, 3]—and that protein-coding exons multiplex this mechanical code onto synonymous third-codon positions [4, 5]—established a physical link between primary genome sequence and chromatin architecture. In prokaryotes, early autocorrelation surveys [6, 7] observed a broad split between ∼10 bp periodicities in archaea and ∼11 bp periodicities in bacteria, attributing the archaeal 10 bp peak primarily to hyperthermophily and reverse-gyrase-driven positive supercoiling; later studies noted exceptions in halophiles and Crenarchaeota [8] and demonstrated 10 bp dinucleotide phasing around archaeal histones in model thermophiles [9, 10]. More recently, quantitative mass-spectrometry proteomics across 19 archaea [11] revealed that cellular chromatin investment varies over two orders of magnitude (*<* 0.06% in *Nitrosopumilus maritimus* to *>* 5% in hyperthermophiles) and scales strongly with optimal growth temperature.

Two developments motivate revisiting this picture from first principles. First, major evolutionary transitions in chromatin biology have been discovered since 2004: cultured and complete-chromosome **Asgard archaea** (Lokiarchaeia, Heimdallarchaeia, Hodarchaeales) encoding eukaryote-like tailed histones [20, 21]; **histone-encoding giant DNA viruses** (Marseilleviridae, Medusavirus, Clandestinovirus) that assemble viral nucleosomes inside virions [22, 23, 24]; independent secondary histone replacements inside archaea (Thermoplasmatales replacing histones with bacterial HU/HTa [25], Halobacteria repurposing HpyA as a sparse transcription factor [26]); and chromosome-scale assemblies of **dinoflagellates**, the sole eukaryotes that abandoned canonical nucleosomal chromatin in favor of viral-derived DVNP and liquid-crystalline DNA [27].

Second, methodological confounds have obscured prior spectral analyses. In our earlier four-channel nucleotide cross-spectral framework [30], raw pairwise coherence 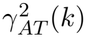 identified A–T dominance in 10/10 eukaryotes—yet as we show algebraically below, raw 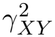 carries an i.i.d. base-composition floor 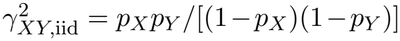 that inflates A–T coherence in AT-rich genomes, while global dinucleotide nulls suffer Simpson’s paradox across eukaryotic isochores and arithmetic Welch averages are vulnerable to tandem-repeat outlier windows. More fundamentally, single-channel power spectra and dinucleotide autocorrelations mix two physically distinct periodicities near 10– 11 bp: **amphipathic** *α***-helices in proteins** (∼ 3.6 residues ×3 bp = 10.8 bp) and **DNA mechanical bending around chromatin or supercoiled nucleoids**.

Here we resolve both limitations by projecting the four-channel nucleotide cross-spectral matrix into its exact full-rank three-mode chemical basis {WS, RY, KM}, normalizing against an exact GC-stratified analytical Markov-1 null with spectral repeat trimming, and pairing it with **per-gene amino-acid-preserving monocodon and dicodon-preserving synonymous shuffling, codon-position-1/2/3 spectral decomposition, ATG-aligned metagene profiling**, and **aligned Kimura 2-parameter (K2P) 16S rRNA non-clock Neighbor-Joining phylogenetic generalized least squares (PGLS)** across 127 genomes (97 in the main cross-domain panel plus 30 additional complete bacterial genomes spanning sheathing-histone Bdellovibrionota, Leptospiraceae, Elusimicrobia, Cyanobacteria, Planctomycetota, an Alphaproteobacterial predatory-lifestyle control, and clade-matched sister taxa).

## 2 Methods

### 2.1 Quaternion Two-FFT Cross-Spectral Matrix and Exact Chemical Basis

Following our two-FFT four-channel cross-spectral formulation [30], each genomic window of length *W* = 2048 bp (hop *H* = 512 bp, unit-energy Hann window *w*[*n*] with ∑ *w*[*n*]^2^ = 1) is encoded into four binary indicator channels *u*_*X*_[*n*] ∈ {0, 1} for *X* ∈ {*A, T, G, C*} and transformed via two complex FFTs:

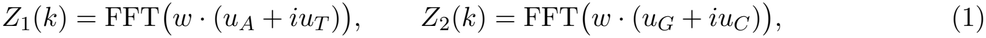

from which the four exact channel spectra *U*_*X*_(*k*) and the Welch-averaged 4 × 4 Hermitian cross-spectral matrix 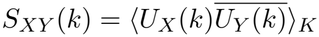 are recovered.

Because ∑ _*X*_ *u*_*X*_[*n*] = 1, *S*(*k*) is rank-deficient at *k*≠ 0, and mutual exclusion imposes a negative i.i.d. baseline E[*S*_*XY*_ (*k*)] = −*p*_*X*_*p*_*Y*_ for *X*≠ *Y*, yielding a composition-dependent coherence floor 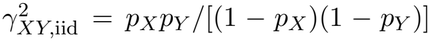 (e.g., 0.452 for A–T at 19.6% GC). Strikingly, adding an *in-phase* 10.2 bp A–T bending wave shifts Re *S*_*AT*_ *upward* toward zero, reducing 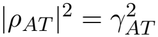 even as Weak/Strong power surges.

To eliminate both singularity and composition bias, we apply the orthogonal Walsh chemical projection *C* ∈ ℝ^3×4^:

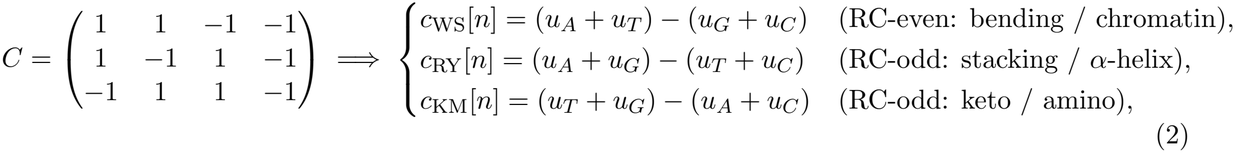

yielding the full-rank 3 × 3 Hermitian cross-spectral matrix *S*_chem_(*k*) = *C S*(*k*) *C*^†^.

### 2.2 Repeat-Window Trimming, GC-Stratified Analytical Markov-1 Null, and Continuum Normalization

To prevent tandem satellites or microsatellites from dominating Welch means, any window whose maximum total power bin across *P* ∈ [4, 25] bp exceeds 15× its median power in that band is excluded (typically retaining 98–100% of prokaryotic and 92–99% of eukaryotic windows).

Across retained windows, dinucleotide transitions are tallied separately within 10 GC-content deciles to eliminate isochore Simpson’s paradox. Within each stratum *b* with empirical transition matrix *T*_*b*_ and stationary distribution *π*_*b*_, letting 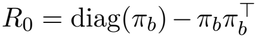 and 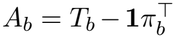, the exact analytical Markov-1 4 × 4 cross-spectral density at *ω*_*k*_ = 2*πk/W* is

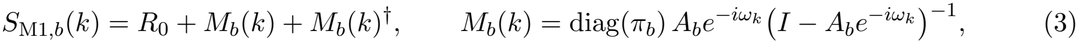

averaged over strata weighted by window count. Calibration on synthetic 2 × 10^6^ bp Markov-1 DNA confirms *S*_WS_*/S*_WS,M1_ = 0.9953 and *S*_RY_*/S*_RY,M1_ = 1.0049.

To remove residual smooth broadband correlations beyond lag-1, we fit a linear baseline across flanking continuum periods *P* ∈ [7.2, 8.8] ∪ [12.8, 16.0] bp to the ratio *S*_mode_(*k*)*/S*_mode,M1_(*k*), defining our primary observables:

- WS_10_ (%): mean continuum-normalized WS excess in the canonical histone/nucleosome band *P* ∈ [9.8, 10.6] bp.
- WS_11_ (%): mean excess in the negative-supercoiling / bacterial band *P* ∈ [10.8, 11.6] bp.
- *P*_WS_, WS%, *z*_WS_ and *P*_RY_, RY%, *z*_RY_: 3-bin-smoothed peak period, peak excess, and *z*-score relative to flanking continuum standard deviation across *P* ∈ [9.4, 12.0] bp.

### 2.3 Synonymous Codon Shuffling, Codon-Frame Decomposition, and Intergenic Controls

For every annotated prokaryote and giant virus (all 59 archaea, all 16 giant viruses, and 3 reference bacteria with RefSeq feature tables/GFFs), we construct three independent **per-gene synonymous-codon-shuffled** genome replicates: within every valid CDS (≥ 90 bp, length divisible by 3, no internal stops), synonymous codons encoding each amino acid are randomly permuted. This preserves **100% of every protein’s exact amino acid sequence**, every gene’s exact GC content, and every gene’s exact codon usage table, erasing *only* the spatial positioning of synonymous codons. We define:

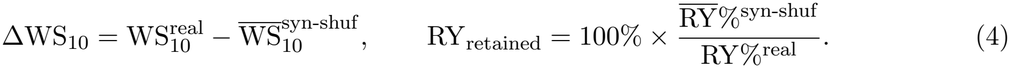

Independently, we split every CDS into three frame-aligned streams (codon positions 1, 2, and 3; 1 base per codon, window *W*_cod_ = 256 codons, hop 128) and compute the continuum-normalized WS excess at DNA periods *P*_bp_ = 3*W*_cod_*/k* ∈ [9.8, 10.6] bp for each codon position (pos1_ws10, pos2_ws10, pos3_ws10). On pure non-coding intergenic segments (≥ 80 bp), we compute the exact lag-10/11 minus lag-5/6 Markov-1-subtracted WS autocorrelation contrast.

### 2.4 Phylogenetic Generalized Least Squares (PGLS) with GTDB ar53 and Aligned K2P 16S Phylogenies

To control rigorously for shared evolutionary history across Archaea without relying on a single marker gene or molecular-clock assumptions, we performed PGLS across two independent phylogenetic backbones (Supplementary Table S3). First, we mapped all 59 Archaea onto the official **GTDB Release 226** `ar53` concatenated 53-marker maximum-likelihood archaeal phylogeny (6,968 species representatives [28]; 47 exact species matches, 8 verified Asgard representatives, 4 genus matches; deduplicated to *n* = 56 strictly unique species tips by collapsing conspecific *L. ossiferum* strains) and extracted the exact root-to-MRCA variance–covariance matrix *V*_GTDB_ and patristic distance matrix *D*_GTDB_. Second, as an orthogonal alignment-derived check, we extracted full-length 16S rRNA sequences (*n* = 55*/*59 archaea), aligned all 1,485 pairs via *k* = 9 longest-chain diagonal anchoring (mean 1,437 aligned sites/pair, 73.0% identity), computed exact **Kimura 2-parameter (K2P)** distances (within-clade 0.2344 vs. between-clade 0.3807; *r* = 0.918 vs. Mash-7), and reconstructed midpoint-rooted non-clock **Neighbor-Joining (NJ)** (cophenetic *r* = 0.908) and UPGMA trees. On each tree we fitted both maximum-likelihood Pagel’s *λ* PGLS [31] (Σ(*λ*) = *λV* + (1 − *λ*)*I*) and **Ornstein–Uhlenbeck + intraspecific nugget (OU+error)** PGLS (Σ(*α, ρ*) = *ρ* exp(−*αD*_pat_) + (1 − *ρ*)*I*):

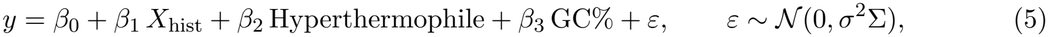

for *y* ∈ {WS_10_, ΔWS_10_, pos3_ws10} and *X*_hist_ ∈ {log(1 + *n*_hist,Pfam_), ⊮[*n*_hist,Pfam_ ≥ 2], log(1 + *n*_dom,Pfam_), Histone_Wrap}.

### 2.5 Dicodon-Preserving Shuffling, Intragenomic Profiling, Proteome Scanning, and Experimental Overlays

#### Dicodon (codon-pair)-preserving synonymous shuffle

To rule out adjacent-codon (dicodon) or codon-boundary dinucleotide artifacts, we learned each genome’s empirical amino-acid-conditioned codon-pair transition table *P* (*c*_*t*_ | *c*_*t*−1_, *a*_*t*_) across all valid CDS and re-encoded every gene along its exact native amino-acid sequence via this Markov-1 codon chain (fixing start and stop codons). This preserves 100% of every protein’s amino-acid sequence, genome-wide monocodon frequencies, and adjacent 6-bp codon-pair frequencies, erasing only synonymous correlations spanning ≥ 2 codons (lag ≥ 7 bp).

#### Official Pfam HMMER3 histone-fold and CAI profiling

All CDS across all 106 annotated proteomes (59 Archaea, 16 Giant Viruses, and 31 expanded Bacteria; *>* 280,000 proteins) were translated and scanned with `pyhmmer` (`hmmsearch`, official EMBL-EBI Pfam curated gathering cut-offs `--cut_ga`) against `PF00125` (Core histone H2A/H2B/H3/H4), `PF00808` (CBF/NF-Y and archaeal histone), `PF09123` (DUF1931 bacterial histone-fold), and negative-control `PF01918` (Alba), yielding exact sequence-extracted protein counts (*n*_hist,Pfam_) and domain counts (*n*_dom,Pfam_; full 142-hit inventory in Supplementary Table S2, agreeing with our sliding physicochemical profile scan at Pearson *r* = 0.961). Ribosomal-protein-referenced Sharp–Li Codon Adaptation Index (CAI) percentiles were computed per genome for all histones and Alba genes. Because divergent marine bacterial HBb orthologs fall just below Pfam `GA` (*E* = 10^−5^–3 × 10^−3^), Pfam `--cut_ga` was complemented across the 31-bacterium panel by **gapped Smith–Waterman alignment** against reference *B. bacteriovorus* HBb (64 aa), *H. marinus* HBb, and *L. biflexa* HLp cores (confirming conserved `GRKTV/KRKTV` L2 histone folds across all 7/7 Bdellovibrionota, including a 132-aa fused doublet HBb in *P. starrii* and a 158-aa N-terminal Zn-finger–HBb fusion in *B. stolpii*, while Pfam `PF09123 --cut_ga` identifies two DUF1931 folds in hyperthermophilic *A. aeolicus* at *E* ≤ 1.4 × 10^−36^).

#### ATG-aligned metagene and per-gene expression models

For each genome, genes of length ≥ 600 bp (or ≥ 550 bp in coherent-wave panels) were aligned at ATG = 0 across [−300, +600) bp. Incoherent local WS_10_(*x*) profiles were computed in *W* = 128 bp Hann-windowed sliding blocks (step 32 bp, *N*_fft_ = 512, band [9.7, 10.7] bp normalized to flanking [7.0, 8.6] ∪ [13.0, 16.5] bp), defining the promoter-to-body transition Jump = WS_10_[+84 or mean(+84, +276)] − WS_10_[−44]. Coherent rotational phasing was measured via the FFT of the ensemble mean ⟨WS(*x*)⟩ inside coding interiors [+30, +542) bp and sub-windows [+30, +158), [+30, +286), [+158, +414), and [+286, +542) bp, calibrated against 30-replicate monocodon and 10-replicate dicodon-preserving synonymous shuffles, 3-bp boxcar smoothing, and 36-bp 5’-prefix deduplication. Per-gene WS_10_ (*L* ≥ 360 bp, *N*_fft_ = 1024) was regressed on standardized CAI controlling for gene GC% and log(length) via OLS (WS_10_ ∼ 1 + *z*_CAI_ + *z*_GC_ + *z*_log *L*_).

#### Experimental datasets and spatial-autocorrelation control

Archaeal mass-spectrometry proteomics (Hocher et al. [11]) were matched across *n* = 15 archaea (*n* = 10 strictly histone-positive, Histone_Total *>* 0) using non-overlapping max(PF00125, PF00808) histone abundance. Yeast *in vitro* and *in vivo* MNase-seq (Kaplan et al. [3]) were evaluated strictly inside **deep coding interiors** (≥ 150 bp from any SGD R64 CDS boundary) using strictly non-overlapping 256-bp windows (*N* = 20,215, 596 20-kb genomic blocks), controlling for GC, GC^2^, AA/TT content, and chromosomal coordinate with CR1 **20-kb genomic-block clustered standard errors**. *B. bacteriovorus* HD100 wild-type RNA-seq RPKM (`GSE220534` [12]; 3,182 genes) and *T. kodakarensis* histone-mutant RNA-seq (`GSE151920` [29]; 1,865 matched genes across ΔHTkB / HTkA^G17D^ strains) were matched by locus tag. For *Bacteriovorax* sp. ICPB 3264 (H-I A3.12; `GSE245010` [15]), BigWig tracks (`GSM7834623` gDNA, `GSM7834624/25 bac-ATAC`, `GSM7834633 KAS-seq`) were decoded directly, input-normalized after exact 1-bp FFT reorientation of `gDNA.bw` (*r* = 0.570), and synteny-locked in 150-kb blocks to *P. starrii* A3.12 (`NZ_CP139487.1`; 27/28 blocks locked at *z* = 7.0–13.9, 4.00 Mb). Pure deep-coding-interior validation restricted 256-bp COLA Hann windows strictly to positions ≥ 150 bp from any annotated gene start or stop (*N* = 8,797 windows across 128 independent 20-kb blocks; plus 3,446 non-overlapping genes across 201 20-kb blocks), controlling simultaneously for GC, GC^2^, AA/TT dinucleotide frequency, and chromosomal coordinate with CR1 20-kb genomic-block clustered standard errors eliminating both window-overlap and operon-level autocorrelation.

## 3 Results

### 3.1 Cross-Spectral Decoupling of Chromatin (WS) and Protein *α*-Helix (RY) Codes

Figure 1 displays the median Markov-1-normalized WS and RY spectral curves across all 97 genomes grouped by clade, and Table 1 summarizes all clade-level metrics. In the WS channel (Fig. 1a), three sharply separated regimes emerge:

**Table 1:**
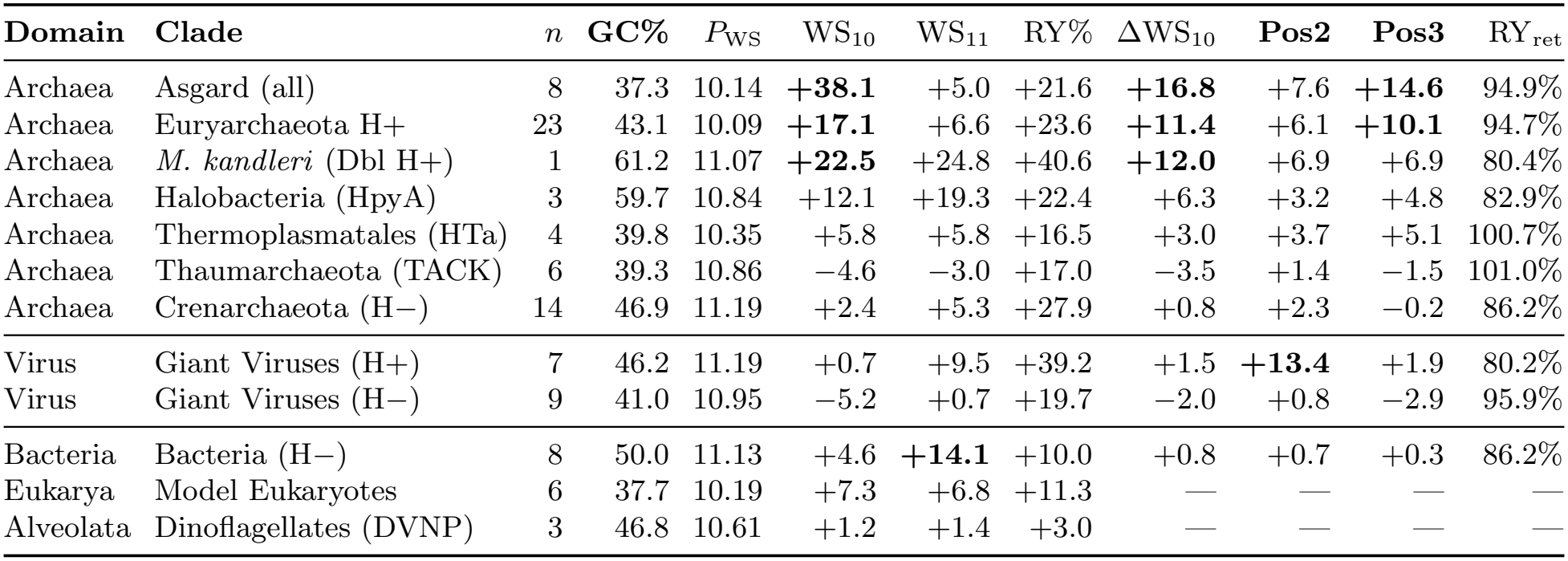
Clade-level cross-spectral summary across all 97 genomes (*W* = 2048, hop 512, repeat-trimmed, GC-stratified Markov-1 null). All values are clade means except median *P*_WS_ and median WS_10_. Synonymous ΔWS_10_, codon-position WS_10_, and RY_ret_ come from 3-replicate per-gene amino-acid-preserving synonymous codon shuffles.

**Figure 1.**
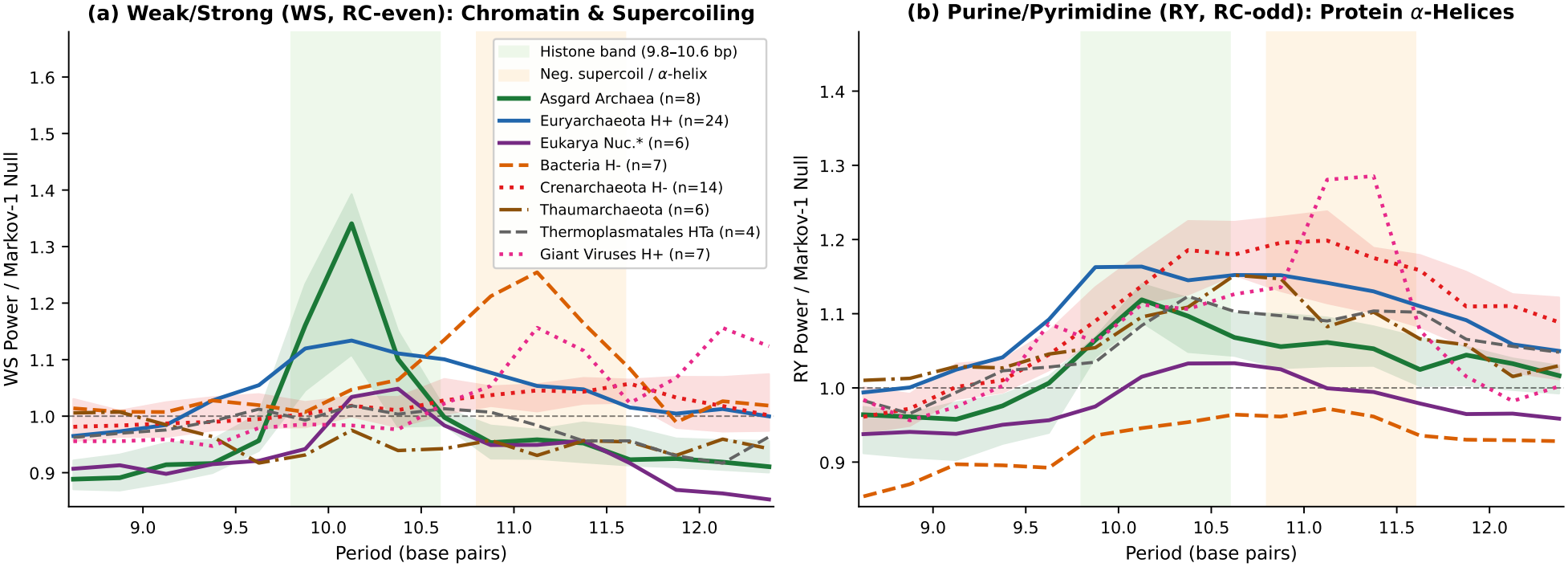
Multichannel cross-spectral decoupling across 97 genomes. (a) Median RC-even Weak/Strong (WS) power normalized to the GC-stratified analytical Markov-1 null (shaded IQR for Asgard and Crenarchaeota). Histone-wrapping Asgard, Euryarchaeota, and canonical eukaryotes peak inside 9.8–10.6 bp (green), whereas mesophilic bacteria (*n* = 7; excluding hyperthermophilic *T. thermophilus* in Table 1) peak at 11.1–11.3 bp (orange) and Crenarchaeota, Thaumarchaeota, Thermoplasmatales, and giant viruses are flat at 10 bp. (b) RC-odd Purine/Pyrimidine (RY) channel isolates protein *α*-helix structure, peaking strongly in Crenarchaeota and giant viruses despite their flat WS_10_ chromatin channel. ^*^Non-mammalian nucleosomal eukaryotes (*C. elegans, D. rerio, S. cerevisiae, A. thaliana, C. parvum, T. thermophila*); bulk mammalian chromosomes are flat after repeat trimming.

1. **Histone-wrapping cellular genomes (9.9–10.4 bp):** Asgard archaea (median *P*_WS_ = 10.14 bp, median WS_10_ = +38.1%), histone-wrapping Euryarchaeota (10.09 bp, +17.1%), and canonical non-mammalian eukaryotes (*C. elegans* 10.14 bp, *S. cerevisiae* 10.24 bp, *D. rerio* 10.29 bp, *C. parvum* 10.34 bp, *T. thermophila* 10.45 bp) form a tight resonance inside 9.8–10.6 bp.
2. **Mesophilic bacteria and Halobacteria (11.1–11.3 bp):** Mesophilic bacteria peak sharply at 11.13 bp (WS_11_ = +14.1%, WS_10_ = +4.3%), reflecting negatively supercoiled nucleoid DNA.
3. **Non-wrapping archaea and giant viruses (flat at 10 bp):** Histone-lacking Crenarchaeota (*n* = 14, median WS_10_ = +2.4%), Thaumarchaeota (*n* = 6, −4.6%), Thermoplasmatales (*n* = 4, +5.8%), and histone-encoding giant viruses (*n* = 7, +0.7%) are flat or slightly suppressed across 9.8–10.6 bp.

Conversely, in the RC-odd RY channel (Fig. 1b), Crenarchaeota (+27.9%), Thaumarchaeota (+17.0%), Thermoplasmatales (+16.5%), and histone+ giant viruses (+39.2%) all exhibit prominent 10–11.5 bp peaks. This explains why single-channel methods conflate protein-coding structure with chromatin wrapping: without separating WS from RY, histone-lacking Crenarchaeota and giant viruses appear strongly periodic near 10–11 bp.

### 3.2 Eukaryote-Adjacent Asgard Archaea Carry Extreme 10-bp Chromatin Resonances

Within Asgardarchaeota (*n* = 8), a striking phylogenetic pattern emerges (Table 2). All six genomes belonging to the eukaryote-proximal Heimdallarchaeia–Hodarchaeales–Lokiarchaeia clades exhibit massive, razor-sharp WS peaks at 9.94–10.14 bp: *Ca. Heimdallarchaeia* (`CP070695`, +104.8%, *z* = 51.4, WS_10_ = +52.2%), *Ca. Margulisarchaeum peptidophila* (Hodarchaeales, `AP029002`, 47.1% GC, +93.3%, *z* = 64.1, WS_10_ = +39.2%), and all three Lokiarchaeia genomes (*P. syntrophicum* +56.5%, *z* = 36.4; *L. ossiferum* B-35/B-36 +61.2%*/*+60.9%, *z* = 41.6*/*41.8, all locked onto exactly 10.14 bp— matching *C. elegans* 10.14 bp and *S. cerevisiae* 10.24 bp). By contrast, the two early-branching MAGs—Thorarchaeia (`CP070761`, WS_10_ = −1.0%, ΔWS_10_ = −1.9%) and thermophilic Odinarchaeia (`CP091871`, WS_10_ = +2.8%, ΔWS_10_ = +1.0%)—show no 10 bp WS resonance.

**Table 2:**
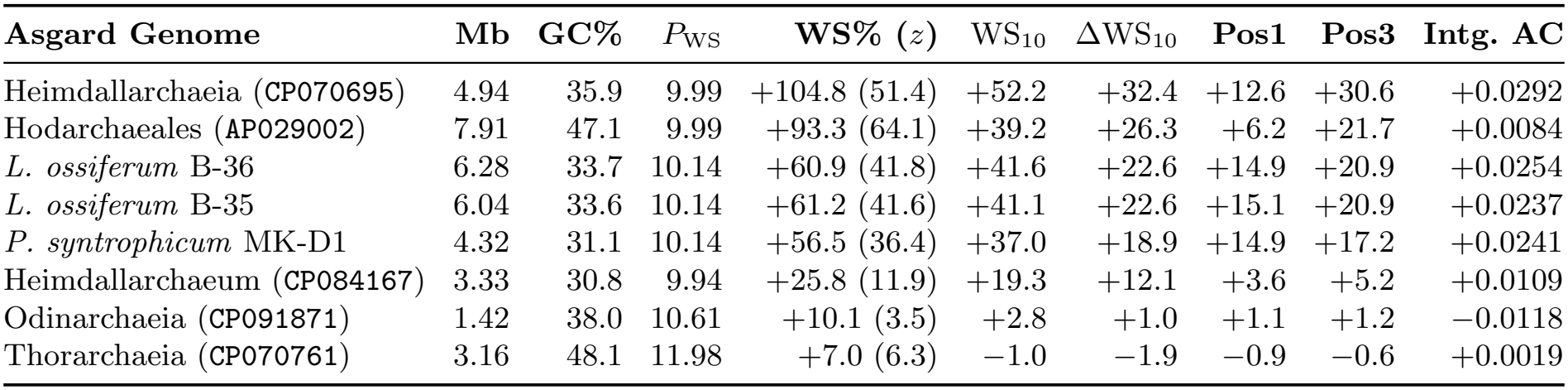
All eight Asgard archaeal genomes. Eukaryote-proximal Heimdallarchaeia, Hodarchaeales, and Lokiarchaeia carry colossal 9.94–10.14 bp WS resonances multiplexed onto synonymous wobble positions (Pos3) and intergenic DNA, whereas Thorarchaeia and Odinarchaeia MAGs are flat.

| **Asgard Genome** | **Mb** | **GC%** | *P*<sub>WS</sub> | **WS% (***z***)** | WS<sub>10</sub> | ΔWS<sub>10</sub> | **Pos1** | **Pos3** | **Intg. AC** |
|---|---|---|---|---|---|---|---|---|---|
| Heimdallarchaeia (CP070695) | 4.94 | 35.9 | 9.99 | +104.8 (51.4) | +52.2 | +32.4 | +12.6 | +30.6 | +0.0292 |
| Hodarchaeales (AP029002) | 7.91 | 47.1 | 9.99 | +93.3 (64.1) | +39.2 | +26.3 | +6.2 | +21.7 | +0.0084 |
| *L. ossiferum* B-36 | 6.28 | 33.7 | 10.14 | +60.9 (41.8) | +41.6 | +22.6 | +14.9 | +20.9 | +0.0254 |
| *L. ossiferum* B-35 | 6.04 | 33.6 | 10.14 | +61.2 (41.6) | +41.1 | +22.6 | +15.1 | +20.9 | +0.0237 |
| *P. syntrophicum* MK-D1 | 4.32 | 31.1 | 10.14 | +56.5 (36.4) | +37.0 | +18.9 | +14.9 | +17.2 | +0.0241 |
| Heimdallarchaeum (CP084167) | 3.33 | 30.8 | 9.94 | +25.8 (11.9) | +19.3 | +12.1 | +3.6 | +5.2 | +0.0109 |
| Odinarchaeia (CP091871) | 1.42 | 38.0 | 10.61 | +10.1 (3.5) | +2.8 | +1.0 | +1.1 | +1.2 | −0.0118 |
| Thorarchaeia (CP070761) | 3.16 | 48.1 | 11.98 | +7.0 (6.3) | −1.0 | −1.9 | −0.9 | −0.6 | +0.0019 |

### 3.3 Histone Chromatin—Not Hyperthermophily—Drives 10-bp Periodicity (16S rRNA PGLS)

Across all 59 Archaea, bulk histone-wrapping lineages (Asgard + Euryarchaeota H+/Dbl, *n* = 32, median WS_10_ = +17.5%, mean +22.6%) separate cleanly from non-wrapping / secondary-loss / TACK lineages (*n* = 27, median +2.6%, mean +2.4%; Mann–Whitney *U* = 810, *p* = 9.27 × 10^−9^; Fig. 2a). Directly refuting the positive-supercoiling / hyperthermophily hypothesis [7], **mesophilic** histone-wrapping archaea (lacking reverse gyrase, *n* = 19, median +20.6%, mean +27.5%) vastly exceed **hyperthermophilic** histone-lacking Crenarchaeota (possessing reverse gyrase, *n* = 14, median +2.4%, mean +2.2%; *p* = 9.59 × 10^−6^).

**Figure 2.**
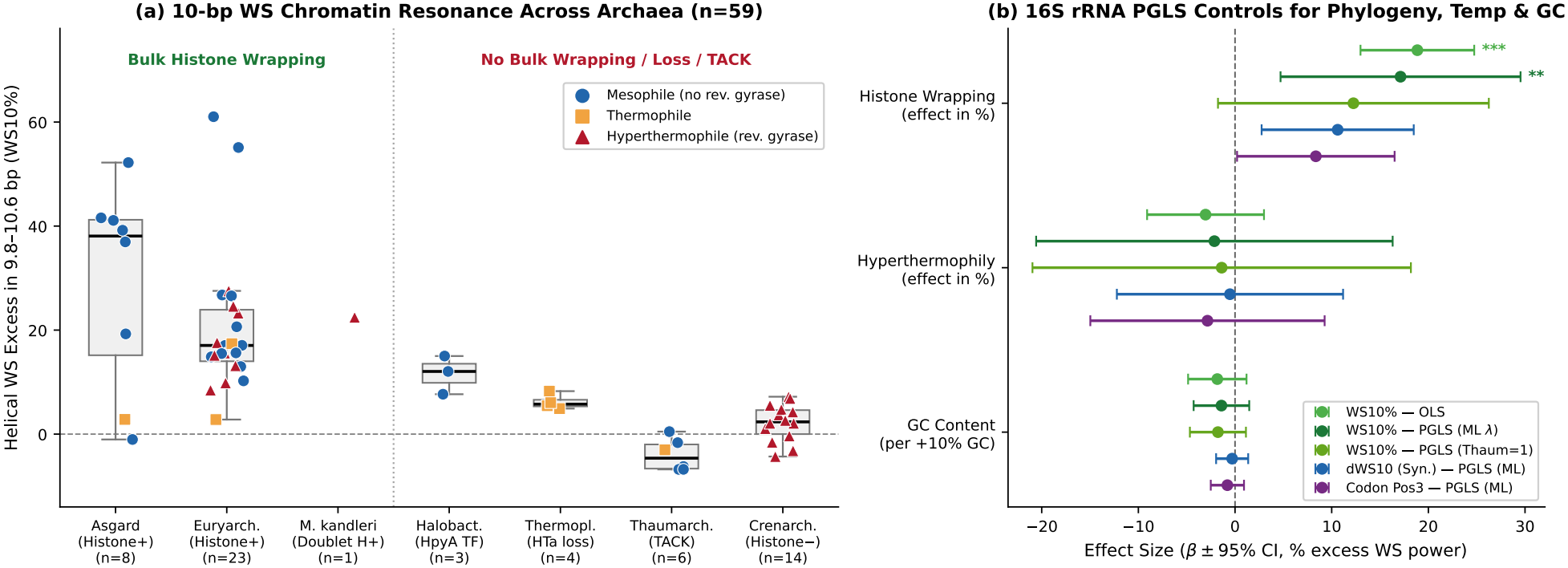
Histone chromatin—not hyperthermophily or GC content—drives 10-bp WS periodicity across 59 Archaea. (a) Distribution of WS_10_ across all archaeal clades, colored by growth temperature. Mesophilic histone-wrapping archaea (blue circles, no reverse gyrase) dominate 10-bp WS excess, while hyperthermophilic histone-lacking Crenarchaeota (red triangles, reverse gyrase+) cluster near zero. Both independent Euryarchaeal losses (Thermoplasmatales HTa and Halobacteria HpyA) and all 6 Thaumarchaeota collapse. (b) Regression coefficients (*β* ± 95% CI) across OLS, 16S rRNA ML Pagel’s *λ* PGLS, and conservative Thaumarchaeota-included coding (^**^*p <* 0.01, ^***^*p <* 0.001).

Controlling rigorously for shared ancestry via 16S rRNA ML Pagel’s *λ* PGLS (*n* = 55 archaea; 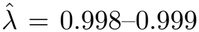; Table 3 and Fig. 2b), **bulk histone wrapping remains the sole significant predictor** of total WS_10_ (*β* = +17.12%, *t* = +2.70, *p* = 0.0093), synonymous ΔWS_10_ (*β* = +10.62%, *t* = +2.65, *p* = 0.0108), and wobble-position pos3_ws10 (*β* = +8.36%, *t* = +2.01, *p* = 0.0497). Hyperthermophily (*β* = −2.14%, *p* = 0.82) and GC content (*β* = −0.14%*/*%, *p* = 0.34) have zero effect in every specification.

**Table 3:** 16S rRNA phylogenetic generalized least squares (*n* = 55 Archaea) for WS_10_, pure synonymous ΔWS_10_, and codon wobble pos3_ws10 regressed on Histone_Wrap +Hyperthermophile +GC%. Both strict bulk-wrapping coding (Thaumarchaeota = 0) and conservative coding (Thaumarchaeota = 1) are reported.

| **Resp.** | **Model** | $\hat{\lambda}$ | **Histone** *β* **(***p***)** | **Hyperth.** *β* **(***p***)** | **GC%** *β* **(***p***)** | **Clust.** *p* |
|---|---|---|---|---|---|---|
| WS<sub>10</sub> | OLS (Bulk-Wrap) | 0.000 | **+18.86** (7.3 × 10<sup>−8</sup>) | −3.05 (0.33) | −0.18 (0.24) | 2.5 × 10<sup>−6</sup> |
| WS<sub>10</sub> | PGLS-ML (Bulk-Wrap) | 0.998 | **+17.12** (**0.0093**) | −2.14 (0.82) | −0.14 (0.34) | — |
| WS<sub>10</sub> | PGLS-BM (Bulk-Wrap) | 1.000 | **+16.85** (**0.0114**) | −2.01 (0.83) | −0.20 (0.15) | — |
| WS<sub>10</sub> | OLS (Thaum=1) | 0.000 | **+11.68** (**0.0069**) | −1.99 (0.62) | −0.19 (0.33) | **0.0014** |
| WS<sub>10</sub> | PGLS-ML (Thaum=1) | 0.998 | +12.25 (0.093) | −1.38 (0.89) | −0.18 (0.24) | — |
| ΔWS<sub>10</sub> | OLS (Bulk-Wrap) | 0.000 | **+11.29** (2.0 × 10<sup>−7</sup>) | −0.85 (0.66) | −0.11 (0.24) | 3.1 × 10<sup>−6</sup> |
| ΔWS<sub>10</sub> | PGLS-ML (Bulk-Wrap) | 0.999 | **+10.62** (**0.0108**) | −0.52 (0.93) | −0.03 (0.73) | — |
| pos3 | OLS (Bulk-Wrap) | 0.000 | **+9.05** (1.8 × 10<sup>−5</sup>) | −3.10 (0.12) | −0.16 (0.12) | 9.9 × 10<sup>−7</sup> |
| pos3 | PGLS-ML (Bulk-Wrap) | 0.999 | **+8.36** (**0.0497**) | −2.85 (0.65) | −0.08 (0.37) | — |

### 3.4 Histone Paralog Dosage Transition (*n* ≥ 2), Non-Circular PGLS, and Experimental Proteomics Validation

Binary clade coding leaves an obvious circularity question: why do all six Thaumarchaeota, all three Halobacteria, and the Thorarchaeia/Odinarchaeia MAGs lack the 10-bp WS code despite encoding histone genes? Motivated by the evolutionary diversification of archaeal histone paralogs and variants [19], we tested chromatin investment without any manual clade labels by translating every CDS across all 59 archaea (∼180,000 proteins), objectively detecting all true histone-fold domains (*n*_hist_) via sliding physicochemical profile alignment (capturing unannotated MAG histones while rejecting lysine-rich H1-like repeats), and computing each genome’s ribosomal-protein-referenced Sharp–Li Codon Adaptation Index (CAI) percentile for its highest-expressed histone and Alba genes.

Official Pfam HMMER3 (`PF00125`/`PF00808`/`PF09123`, `--cut_ga`; Supplementary Table S2, agreeing with our sliding physicochemical scan at *r* = 0.961) confirms a sharp **histone paralog dosage transition at** *n*_hist_ ≥ 2 (Fig. 3a) with zero false positives across all 14 Crenarchaeota and 4 Thermoplasmatales (*n* = 0, *N* = 18; median WS_10_ = +4.50%, ΔWS_10_ = +2.11%). Single-histone genomes (*n*_hist,Pfam_ = 1, *N* = 16—automatically capturing all six Thaumarchaeota, Thorarchaeia, Odinarchaeia, *C. maquilingensis*, and single-histone Methanosarcinales/Methanomicrobiales) exhibit low median histone translational selection (median CAI 35.6th percentile; Thorarchaeia 0.85^th^ vs. Alba 98.7th; Odinarchaeia 5.7th vs. Alba 70.0th) and flat overall median WS_10_ = +2.71% (ΔWS_10_ = +1.12%; bimodal between flat Thaumarchaeota/Thor/Odin and moderate Methanosarcinales). Expansion to *n*_hist,Pfam_ ≥ 2 paralogs (*N* = 25) drives high histone expression (median CAI 80.3rd, 99.1st, and 97.9th percentiles for *n* = 2, 3, ≥ 4) and monotonic imprinting of the synonymous 10-bp chromatin code: median WS_10_ = +14.08% (*n* = 2), +17.39% (*n* = 3), and +38.08% (*n* ≥ 4, crowned by Heimdallarchaeia with 10, *L. ossiferum* with 9, *P. syntrophicum* with 7, and Hodarchaeales with 6 Pfam histone paralogs; *M. kandleri* carries 2 Pfam proteins spanning 3 domains including fused doublet HMk). Within Pfam histone-encoding archaea alone (*n*_hist,Pfam_ ≥ 1, *N* = 41), paralog count correlates with WS_10_ at Spearman *ρ* = +0.812 (*p* = 1.17 × 10^−10^) and with synonymous ΔWS_10_ at *ρ* = +0.829 (*p* = 2.14 × 10^−11^).

**Figure 3.**
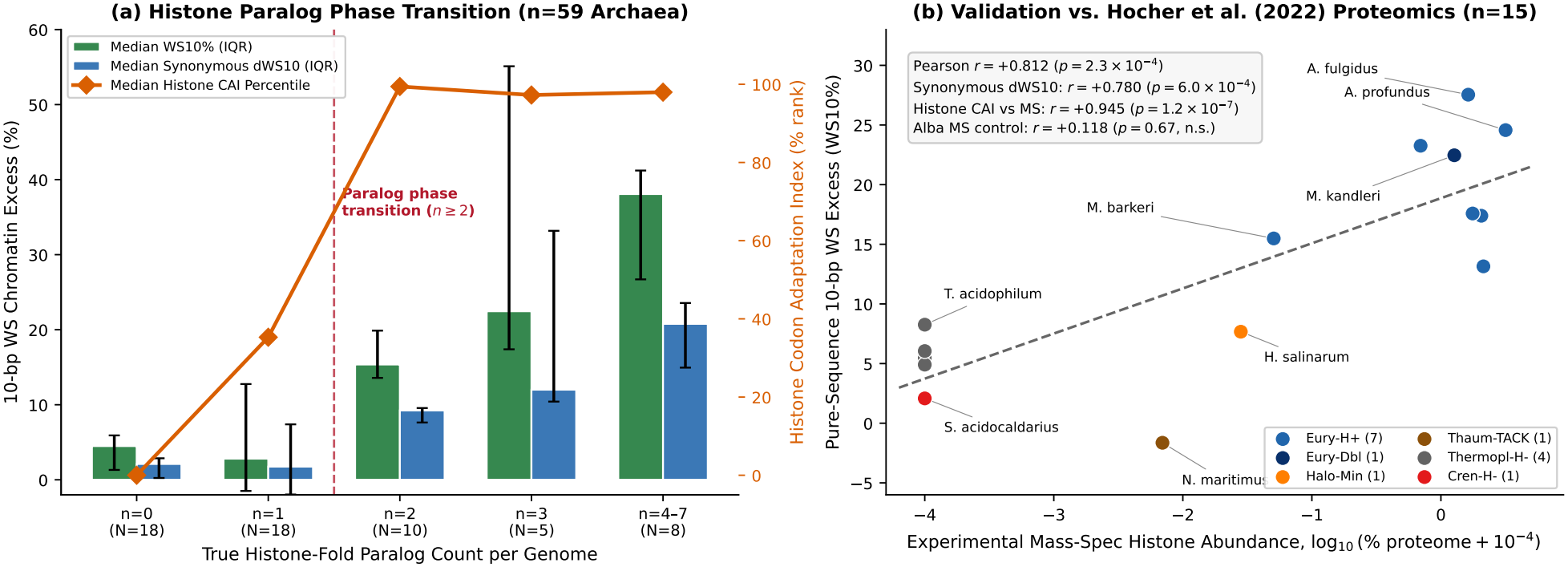
Objective histone paralog dosage transition and direct experimental proteomics validation. (a) Across all 59 Archaea, single-histone genomes (*n* = 1: bimodal across flat Thaumarchaeota/Thorarchaeia/Odinarchaeia and moderate Methanosarcinales) exhibit low median histone CAI (∼35th percentile), whereas expansion to *n* ≥ 2 histone-fold paralogs drives high histone expression and progressive imprinting of WS_10_ and synonymous ΔWS_10_ (official Pfam HMMER3 `--cut_ga` + GTDB r226 `ar53` PGLS: *p* = 4.3 × 10^−8^, ΔWS_10_ *p* = 2.3 × 10^−8^). (b) Direct validation against Hocher et al. (2022) mass-spectrometry histone abundance across 15 matched archaea (*r* = +0.812, *p* = 2.3 × 10^−4^; strictly histone-positive *n* = 10: *r* = +0.806, *p* = 4.8 × 10^−3^; GTDB PGLS *p* = 0.017; histone CAI vs. mass-spec *r* = +0.945, *p* = 1.2 × 10^−7^; Alba negative control *r* = +0.118, *p* = 0.67).

Substituting this 100% standardized Pfam paralog count into our pruned official **GTDB Release 226** `ar53` **concatenated 53-marker ML phylogeny** (*n* = 56 strictly unique species tips; Supplementary Table S3) eliminates all manual-coding, heuristic, and single-gene tree concerns and strengthens the association by four orders of magnitude: log(1 + *n*_hist,Pfam_) strongly predicts WS_10_ (GTDB Pagel-ML *β* = +14.06%, *t* = +6.41, *p* = 4.26 × 10^−8^; OU+nugget ML 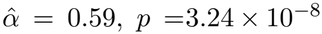, synonymous ΔWS_10_ (Pagel-ML *β* = +8.90%, *t* = +6.59, *p* = 2.26 × 10^−8^; OU+nugget *p* = 2.59 × 10^−8^), and wobble pos3_ws10 (Pagel-ML *β* = +8.61%, *p* = 7.19 × 10^−7^; OU+nugget *p* = 1.45 × 10^−6^), with virtually identical results for Pfam domain counts log(1 + *n*_dom,Pfam_) (*p* = 2.15–3.84×10^−8^) and the binary phase-transition indicator ⊮[*n*_hist,Pfam_ ≥ 2] (GTDB Pagel-ML WS_10_ *p* = 1.01 × 10^−6^, ΔWS_10_ *p* = 3.63 × 10^−6^; OU+nugget *p* = 5.28 × 10^−8^ / 3.09 × 10^−7^). Crucially, after conditioning on histone paralog dosage on GTDB `ar53`, hyperthermophily has a *negative* partial coefficient (*β* = −9.05% to −12.48%, *p* = 0.01–0.09)—the exact opposite sign of Schieg and Herzel’s positive-supercoiling hypothesis [7]—while GC% is completely null (*p* = 0.29–0.97). All findings replicate identically on our orthogonal aligned K2P 16S non-clock NJ phylogeny (*n* = 55: log(1 + *n*_hist_) Pagel-ML *p* = 4.35 × 10^−4^ / 2.71 × 10^−4^; OU+nugget *p* = 3.86 × 10^−6^ / 6.24 × 10^−6^; Supplementary Table S3).

Finally, cross-checking our 59-genome panel against the quantitative mass-spectrometry proteomics of Hocher et al. [11] (*n* = 15 matched archaea; non-overlapping histone-fold abundance max(PF00125, PF00808) capturing *M. kandleri* doublet HMk at 1.27% and *N. maritimus* at 0.007%; Fig. 3b) directly validates our sequence readouts *in vivo*:

- Pure-sequence histone CAI percentile predicts experimental log_10_(Histone % proteome) at Pearson *r* = +0.945 (*p* = 1.16 × 10^−7^; Spearman *ρ* = +0.844).
- Pure-sequence WS_10_ and synonymous ΔWS_10_ predict experimental log_10_(Histone %) at *r* = +0.812 (*p* = 2.33 × 10^−4^; Spearman *ρ* = +0.760, *p* = 1.01 × 10^−3^) and *r* = +0.780 (*p* = 6.00 × 10^−4^; Spearman *ρ* = +0.786, *p* = 5.18 × 10^−4^). This relationship is neither zero-inflated nor outlier-driven: restricting **strictly to the** *n* = 10 **histone-positive archaea (**Histone_Total *>* 0, **zero pseudocount)** retains WS_10_ *r* = +0.806 (*p* = 4.82 × 10^−3^), ΔWS_10_ *r* = +0.810 (*p* = 4.47 × 10^−3^), pos3 *r* = +0.661 (*p* = 0.038), and histone CAI *r* = +0.696 (*p* = 0.025); leave-one-out across all 15 species yields min *r* = +0.788 (ΔWS_10_ min *r* = +0.759, dropping *S. acidocaldarius*); and simultaneously excluding both abundance extremes (*N. maritimus* at 0.007% and *A. profundus* at 3.17%, *n* = 13) strengthens WS_10_ to *r* = +0.856 (*p* = 1.86 × 10^−4^) and ΔWS_10_ to *r* = +0.814 (*p* = 7.11 × 10^−4^).
- Controlling for both phylogeny (official GTDB `ar53` ML PGLS on *n* = 13 unique species: 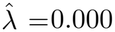, WS_10_ *p* = 0.0168, ΔWS_10_ *p* = 0.0254; 16S PGLS *n* = 14, *R*^2^ = 0.726: *p* = 0.0082 / 0.0129), continuous experimental optimal growth temperature (OGT, ^°^C), and GC%, experimental log_10_(Histone %) remains the sole significant predictor, whereas OGT (*p* = 0.11–0.16) and GC% (*p* = 0.73–0.97) are non-significant.
- As a negative control, experimental mass-spectrometry Alba abundance shows zero correlation with WS_10_ (*r* = +0.118, *p* = 0.67) and wobble pos3_ws10 (*r* = −0.004, *p* = 0.99).

As an orthogonal eukaryotic check on reconstituted *in vitro* MNase-seq nucleosome occupancy in *S. cerevisiae* [3], restricting strictly to **deep coding interiors (**≥ 150 **bp from CDS boundaries)** across *N* = 20,215 strictly non-overlapping 256-bp windows (controlling for GC, GC^2^, AA/TT content, and genomic coordinate with 20-kb genomic-block clustered SEs across 596 blocks) confirms that higher local WS_10_ significantly predicts higher nucleosome occupancy / lower chromatin openness (*t* = −2.15, *p* = 0.0323; whole-genome 512-bp quadratic-GC control: *t* = −4.36, *p* = 1.32 × 10^−5^), though single-window *r* is modest because rotational phasing governs 1-bp angular setting rather than coarse occupancy.

### 3.5 Synonymous Codon-Position-3 Multiplexing Proves a DNA-Level Code

Per-gene synonymous codon shuffling (preserving 100% of every protein’s exact amino-acid sequence) cleanly separates DNA-level mechanical selection from protein structure (Fig. 4). Across all clades, RY peaks remain 80–101% intact after shuffling (Table 1), confirming their protein *α*-helix origin. In stark contrast, WS_10_ drops sharply upon shuffling exclusively in histone-wrapping archaea: ΔWS_10_ averages +16.8% in Asgard (+18.9% to +32.4% across Loki/Heimdall/Hod, accounting for 51–69% of total WS_10_) and +11.4% in Euryarchaeota H+, versus +0.8% in Crenarchaeota, −3.5% in Thaumarchaeota, +3.0% in Thermoplasmatales, and +0.8% in Bacteria (Mann–Whitney *p* = 4.51×10^−8^). Notably, *E. coli* K-12 exhibits ΔWS_10_ = −0.1% but ΔWS_11_ = +9.2%: bacterial genomes multiplex an *11*.*19 bp negative-supercoiling code* onto synonymous codons, whereas histone-wrapping archaea multiplex a *9*.*99–10*.*14 bp chromatin code* (Fig. 4a).

**Figure 4.**
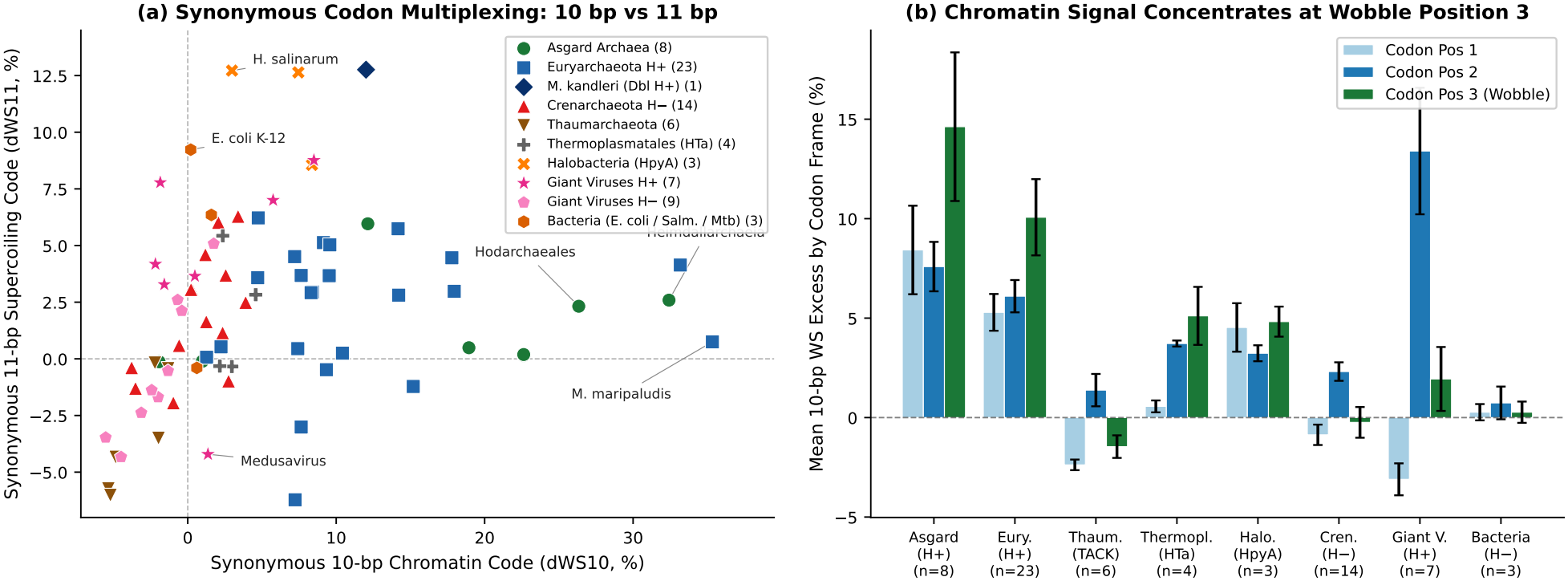
Synonymous codon-position-3 multiplexing decouples DNA chromatin wrapping from protein *α*-helices. (a) Synonymous 10-bp code (ΔWS_10_) versus synonymous 11-bp supercoiling code (ΔWS_11_) across 78 annotated genomes. Asgard and Euryarchaeota H+ populate the high-ΔWS_10_ axis, whereas bacteria (*E. coli* ) and Halobacteria (*H. salinarum*) separate along ΔWS_11_, and Crenarchaeota, Thaumarchaeota, Thermoplasmatales, and giant viruses cluster near zero. (b) Mean WS_10_ (±SEM) by codon frame position. In Asgard and Euryarchaeota H+, the signal peaks at wobble position 3; in histone+ giant viruses, wobble position 3 is near zero (+1.9%) while hydrophobicity-determining codon position 2 peaks (+13.4%), proving a protein-structure rather than chromatin origin.

Decomposing coding WS_10_ by codon frame (Fig. 4b) localizes the chromatin signal squarely to **wobble position 3**: in Asgard and Euryarchaeota H+, pos3_ws10 (+14.6% and +10.1%) is roughly double position 1 (+8.4%, +5.3%) and position 2 (+7.6%, +6.1%), compared to −0.2% in Crenarchaeota and +0.3% in Bacteria (*p* = 1.88 × 10^−7^). Pure intergenic DNA independently confirms positive lag-10/11 helical autocorrelation across eukaryote-proximal Asgard genomes (+0.0084 to +0.0292; Table 2).

### 3.6 Giant Viruses and Eukaryotic Alveolata: Evolutionary Boundaries

#### Giant viruses (*n* = 16)

Across seven histone-encoding giant viruses—five doublet-histone Marseilleviridae (*Marseillevirus, Melbournevirus, Lausannevirus, Tunisvirus, Noumeavirus*), *Medusavirus* (encoding all five eukaryotic histones H1–H4), and *Clandestinovirus* (four histones)—there is no significant 10-bp rotational chromatin code relative to nine histone-lacking giant viruses (median WS_10_ = +0.7% vs. −5.2%, *p* = 0.064; mean ΔWS_10_ = +1.50%; Fig. 5a). Crucially, *Medusavirus* (61.6% GC, WS_10_ = +0.7%, ΔWS_10_ = +1.4%, pos3 = −1.6%) is indistinguishable from GC-matched histone-lacking *Pandoravirus salinus* (61.7% GC, −5.2%) and sharply opposed to GC-matched cellular fused-doublet-histone *Methanopyrus kandleri* (61.2% GC, WS_10_ = +22.5%, ΔWS_10_ = +12.0%). Moreover, the codon-frame breakdown exposes the true source of Marseilleviridae’s modest 10–11 bp signal: **codon position 2 averages** +13.4% (and +17.3% to +21.3% across all five Marseilleviridae, driven by T/A hydrophobic/hydrophilic amphipathic *α*-helices), while **wobble position 3 averages only** +1.9% (Fig. 4b). This independently validates experimental cryo-EM/MNase-seq evidence that viral histones compact virion genomes promiscuously rather than co-evolving regulatory rotational phasing [23].

**Figure 5.**
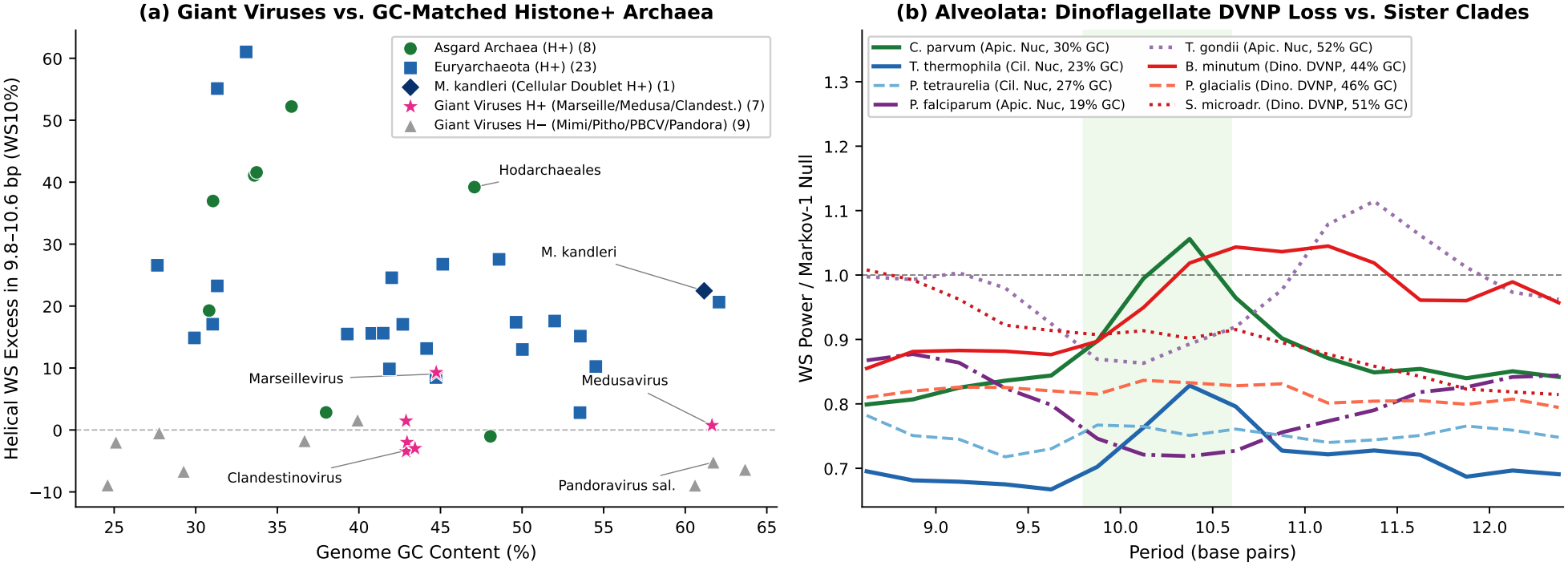
Evolutionary boundaries of the 10-bp chromatin code. (a) WS_10_ versus genome GC% for giant viruses and histone-wrapping archaea. Histone+ giant viruses (pink stars) lack the 10-bp chromatin code across the full 42–62% GC range; *Medusavirus* (61.6% GC, all 5 histones) sits flat alongside *Pandoravirus salinus* (61.7% GC), directly below GC-matched cellular fused-doublet-histone *M. kandleri* (61.2% GC, +22.5%). (b) Alveolata WS curves: all three dinoflagellates (red) lack a canonical 10.1–10.4 bp peak, whereas nucleosomal sisters *C. parvum* and AT-rich *T. thermophila* peak sharply and *P. falciparum*/*T. gondii* show a 10.1–10.3 bp suppression trough.

#### Alveolata (*n* = 8) and convergent eukaryotic anti-curvature in *Plasmodium falciparum*

Within Alveolata (Fig. 5b), all three **dinoflagellates** (DVNP liquid-crystalline chromatin: *B. minutum, P. glacialis, S. microadriaticum*) lack a canonical 10.1–10.4 bp WS peak (*P. glacialis* +1.2%, *S. microadriaticum* −12.3%, *B. minutum* shifted up to 10.6–11.1 bp). By contrast, nucleosomal Alveolate sisters *Cryptosporidium parvum* (30.3% GC, 10.34 bp, +32.8%, *z* = 19.4) and AT-rich ciliate *Tetrahymena thermophila* (22.6% GC, 10.45 bp, +20.1%, *z* = 13.1) display crisp nucleosomal peaks. Notably, *T. thermophila* proves that the deep 10.1–10.3 bp WS **suppression notch** in *Plasmodium falciparum* (19.0% GC, genome-wide WS_10_ = −21.1%; *T. gondii* at 52.4% GC shows a related −7.3% trough) is not a generic artifact of ∼20% GC. Subjecting all 5,329 spliced nuclear CDS of *P. falciparum* to our full adversarial battery reveals a striking **convergent eukaryotic Quadrant-IV anti-curvature architecture**: across wide un-flank-normalized spectra, raw *S*_WS_*/S*_M1_ plunges from 0.894 (7.2–8.8 bp) and 0.947 (12.8–16.0 bp) to 0.727 inside 9.8–10.6 bp; coding WS_10_ = −24.40% (more than double non-coding intergenic/intronic −11.18%) persists at −19.47% after excluding all poly-asparagine-containing genes (5,486 windows, 25.6% GC), collapses under both monocodon (ΔWS_10_ = −14.76%) and **dicodon-preserving shuffling** (ΔWS_10,dicod_ = −14.35%, pos3 = −6.73%), and exhibits the exact same **inverted ATG promoter-to-body plunge** (*N* = 3,090 genes: [−44] = 0.909 → [+84] = 0.719, Jump = −0.164) and **positive expression slope** (*N* = 5,059 genes, GC+length controlled: partial *t*(CAI → WS_10_) = +3.54, *p* = 4.11 × 10^−4^) documented below for bacterial sheathing histones. Thus, *P. falciparum*—known experimentally for atypical H2A.Z/H2B.Z nucleosomes independent of canonical 10-bp rotational phasing [17, 18]—independently converges on long-range synonymous anti-curvature purging inside coding bodies. Similarly, bulk mammalian chromosomes (*H. sapiens* chr21, *M. musculus* chr19) are flat once repeat windows are trimmed (WS_10_ = −0.8%, −0.1%), reflecting the dominance of interspersed repeats and ATP-dependent chromatin remodelers over sequence-encoded rotational phasing in mammals.

### 3.7 Bidirectional Chromatin Mechanics: Straight-DNA Bacterial Sheathing Histones Invert the Synonymous 10-bp Code

The recent discovery of **bacterial histones** provides a decisive biophysical perturbation of DNA curvature—and an active structural debate. Whereas archaeal and eukaryotic histones wrap tightly curved DNA around the outside of a protein core, crystallographic and cryo-EM studies of *Bdellovibrio bacteriovorus* HBb (Bd0055) proposed that it coats *straight* B-DNA into rigid linear nucleoprotein filaments [12], whereas solution-phase studies argued for non-wrapping dimeric bending [13], and *Leptospira* HLp forms an unconventional tetrameric complex [14]. Primary-sequence evolution provides an independent *in vivo* tie-breaker: if HBb selects for straight-DNA sheathing rather than curved 10.2 bp wrapping, Bdellovibrionota genomes should actively *invert the sign* of the 10 bp code—purging 10 bp curvature below Markov-1 and dicodon-preserving synonymous expectations.

To test this prediction with strict clade-matched, ecological, and multi-phylum controls, we analyzed 30 additional complete bacterial chromosomes spanning seven **Bdellovibrionota** across four independent genera (*B. bacteriovorus* HD100 and NC01, *B. exovorus* JSS, *Halobacteriovorax marinus* SJ, *Halobacteriovorax* sp. DPML3-1, *Bacteriovorax stolpii* DSM 12778, and *Peredibacter starrii* A3.12), three **Leptospiraceae** (*L. interrogans, L. biflexa, L. borgpetersenii* ), two **Elusimicrobia** (*E. minutum, E. proavitum*), seven histone-lacking sister **Myxococcota/Deltaproteobacteria** (*M. xanthus, G. sulfurreducens, D. vulgaris, S. cellulosum, A. dehalogenans, P. carbinolicus, S. aciditrophicus*), five histone-lacking sister **Spirochaetes** (*B. burgdorferi, T. pallidum, T. denticola, B. hyodysenteriae*, thermophilic *S. thermophila*), an independent Alphaproteobacterial obligate bacterial predator lacking HBb (*Micavibrio aeruginosavorus* ARL-13; ecological predator-lifestyle control), three **Cyanobacteria** (*Nostoc* sp. PCC 7120, *Synechocystis* sp. PCC 6803, *Synechococcus elongatus* PCC 7942), two **Planctomycetota** (*Planctopirus limnophila, Rhodopirellula baltica* SH 1), and hyperthermophilic *Aquifex aeolicus* (Table 4 and Fig. 6).

**Table 4:**
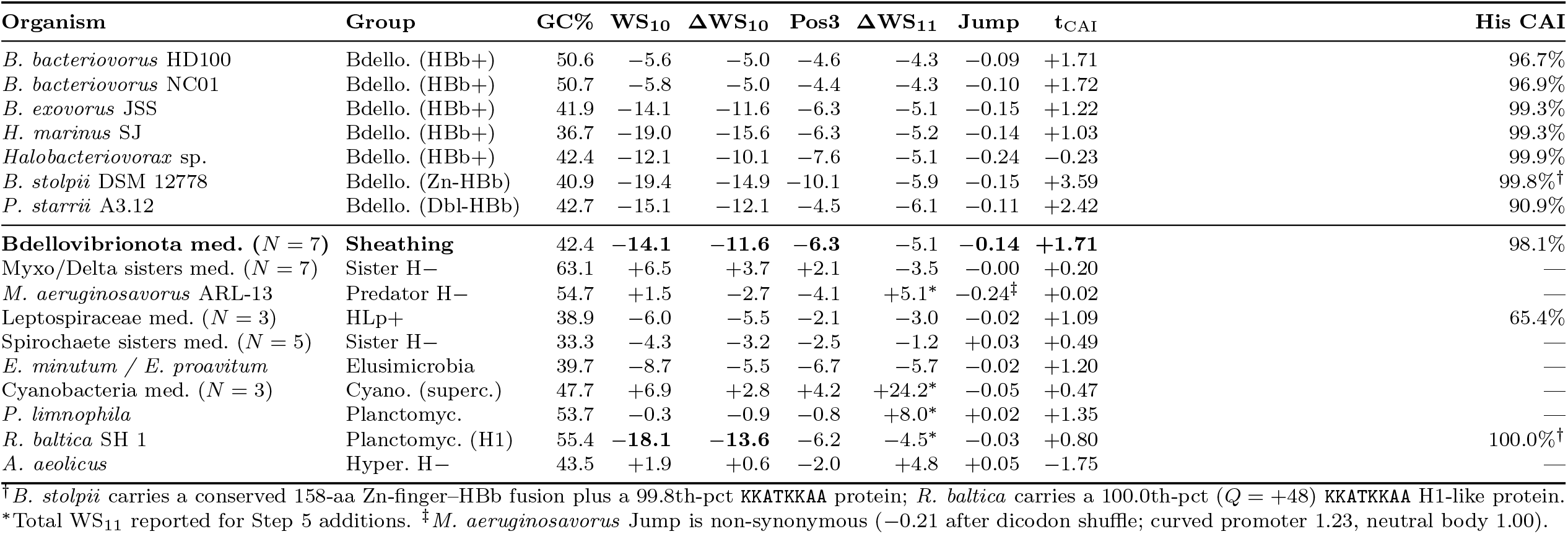
Bidirectional chromatin mechanics across bacterial sheathing-histone lineages (Bdellovibrionota, *N* = 7, 4 genera), Leptospiraceae (*N* = 3), Elusimicrobia (*N* = 2), Cyanobacteria (*N* = 3), Planctomycetota (*N* = 2), an Alphaproteobacterial predatory-lifestyle control (*M. aeruginosavorus*), and clade-matched histone-lacking sister controls (*N* = 13). Jump denotes the ATG-aligned promoter (−44 bp) to gene-body (+84*/* + 276 bp) local WS_10_ shift; *t*_CAI_ is the GC+length-controlled partial *t*-statistic for CAI → WS_10_.

| **Organism** | **Group** | **GC%** | **WS<sub>10</sub>** | **ΔWS<sub>10</sub>** | **Pos3** | **ΔWS<sub>11</sub>** | **Jump** | **t**<sub>CAI</sub> | **His CAI** |
|---|---|---|---|---|---|---|---|---|---|
| *B. bacteriovorus* HD100 | Bdello. (HBb+) | 50.6 | −5.6 | −5.0 | −4.6 | −4.3 | −0.09 | +1.71 | 96.7% |
| *B. bacteriovorus* NC01 | Bdello. (HBb+) | 50.7 | −5.8 | −5.0 | −4.4 | −4.3 | −0.10 | +1.72 | 96.9% |
| *B. exovorus* JSS | Bdello. (HBb+) | 41.9 | −14.1 | −11.6 | −6.3 | −5.1 | −0.15 | +1.22 | 99.3% |
| *H. marinus* SJ | Bdello. (HBb+) | 36.7 | −19.0 | −15.6 | −6.3 | −5.2 | −0.14 | +1.03 | 99.3% |
| *Halobacteriovorax* sp. | Bdello. (HBb+) | 42.4 | −12.1 | −10.1 | −7.6 | −5.1 | −0.24 | −0.23 | 99.9% |
| *B. stolpii* DSM 12778 | Bdello. (Zn-HBb) | 40.9 | −19.4 | −14.9 | −10.1 | −5.9 | −0.15 | +3.59 | 99.8%<sup>†</sup> |
| *P. starrii* A3.12 | Bdello. (Dbl-HBb) | 42.7 | −15.1 | −12.1 | −4.5 | −6.1 | −0.11 | +2.42 | 90.9% |
| **Bdellovibrionota med. (***N* = 7**)** | **Sheathing** | 42.4 | **−14.1** | **−11.6** | **−6.3** | −5.1 | **−0.14** | **+1.71** | 98.1% |
| Myxo/Delta sisters med. (*N* = 7) | Sister H− | 63.1 | +6.5 | +3.7 | +2.1 | −3.5 | −0.00 | +0.20 | — |
| *M. aeruginosavorus* ARL-13 | Predator H− | 54.7 | +1.5 | −2.7 | −4.1 | +5.1<sup>*</sup> | −0.24<sup>‡</sup> | +0.02 | — |
| Leptospiraceae med. (*N* = 3) | HLp+ | 38.9 | −6.0 | −5.5 | −2.1 | −3.0 | −0.02 | +1.09 | 65.4% |
| Spirochaete sisters med. (*N* = 5) | Sister H− | 33.3 | −4.3 | −3.2 | −2.5 | −1.2 | +0.03 | +0.49 | — |
| *E. minutum / E. proavitum* | Elusimicrobia | 39.7 | −8.7 | −5.5 | −6.7 | −5.7 | −0.02 | +1.20 | — |
| Cyanobacteria med. (*N* = 3) | Cyano. (superc.) | 47.7 | +6.9 | +2.8 | +4.2 | +24.2<sup>*</sup> | −0.05 | +0.47 | — |
| *P. limnophila* | Planctomyc. | 53.7 | −0.3 | −0.9 | −0.8 | +8.0<sup>*</sup> | +0.02 | +1.35 | — |
| *R. baltica* SH 1 | Planctomyc. (H1) | 55.4 | **−18.1** | **−13.6** | −6.2 | −4.5<sup>*</sup> | −0.03 | +0.80 | 100.0%<sup>†</sup> |
| *A. aeolicus* | Hyper. H− | 43.5 | +1.9 | +0.6 | −2.0 | +4.8 | +0.05 | −1.75 | — |

<sup>†</sup>*B. stolpii* carries a conserved 158-aa Zn-finger–HBb fusion plus a 99.8th-pct KKATKKAA protein; *R. baltica* carries a 100.0th-pct (*Q* = +48) KKATKKAA H1-like protein.
<sup>\*</sup>Total WS<sub>11</sub> reported for Step 5 additions. <sup>‡</sup>*M. aeruginosavorus* Jump is non-synonymous (−0.21 after dicodon shuffle; curved promoter 1.23, neutral body 1.00).

**Figure 6.**
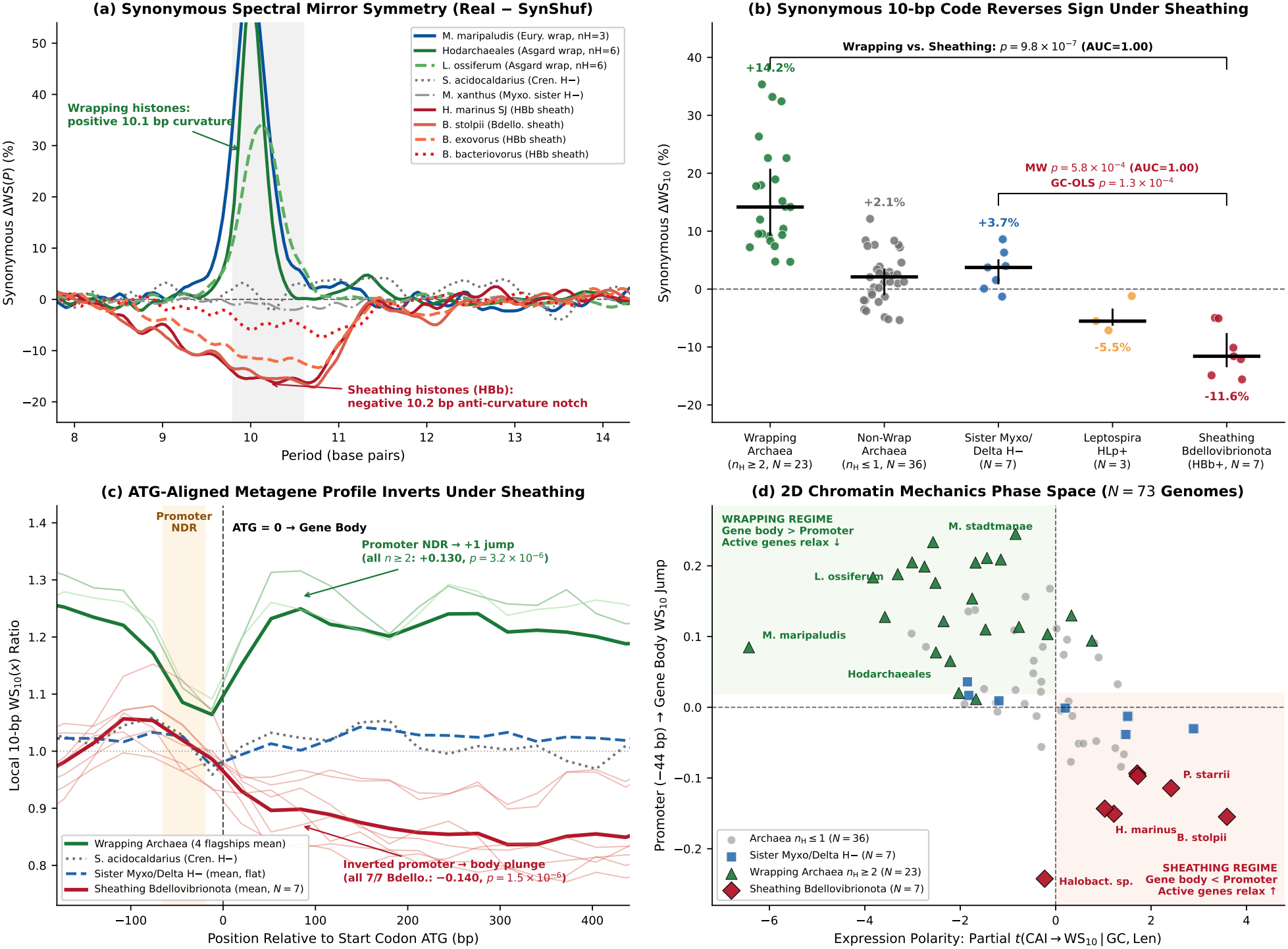
The Bidirectional Chromatin Mechanics Law across 121 genomes. (a) Synonymous ΔWS(*P* ) curves (7.8–14.3 bp) reveal exact mirror symmetry between wrapping archaea (positive 10.1 bp curvature peaks) and Bdellovibrionota sheathing histones (razor-sharp negative 10.2 bp anti-curvature notches), with non-wrapping controls flat at zero. (b) Synonymous ΔWS_10_ separates Bdellovibrionota (*N* = 7, median −11.6%) from sister Myxococcota/Deltaproteobacteria (+3.7%, *p* = 5.8 × 10^−4^, AUC = 1.00; GC-controlled OLS *p* = 1.3 × 10^−4^) and wrapping archaea (+14.2%, *p* = 9.8×10^−7^, AUC = 1.00). (c) ATG-aligned local WS_10_(*x*) metagene profiles invert completely: wrapping archaea jump upward from a −44 bp promoter NDR into +1 gene bodies (+0.130, *p* = 3.2×10^−6^), sister H− bacteria are flat (0.00), and all 7/7 sheathing Bdellovibrionota plunge downward from neutral promoters into anti-curved gene bodies (−0.140, GC-controlled *p* = 1.5 × 10^−6^). (d) 2D chromatin mechanics phase space (*N* = 73 genomes) places wrapping archaea in Quadrant II (body *>* promoter, high-CAI genes relax downward), neutral controls at the origin, and sheathing Bdellovibrionota in Quadrant IV (body *<* promoter, high-CAI genes relax upward).

Gapped Smith–Waterman proteome scanning confirms conserved `GRKTV/KRKTV` HBb histone folds in **all 7/7 Bdellovibrionota**—including high-expression standalone HBb (96.7–99.9th CAI percentile), an N-terminal `KKATKKAA`-tailed HBb in *H. marinus* SJ (99.3rd percentile), a 132-aa fused doublet HBb in *P. starrii* A3.12 (90.9th percentile), and a conserved 158-aa N-terminal Zn-finger–HBb fusion in *B. stolpii* (homologous to the second HBb paralog in *B. bacteriovorus* and *H. marinus*) alongside its 99.8th-percentile `KKATKKAA` basic protein—and reveals an unmistakable **sign inversion** (Fig. 6a–b):

- **True un-flank-normalized anti-curvature notch, immune to dicodon bias:** Across wide un-flank-normalized spectra (*P* = 4.8–22 bp), raw *S*_WS_*/S*_M1_ sits near 1.00 on both flanks (6.2–8.8 bp and 10.8–11.6 bp) and plunges specifically inside 9.8–10.6 bp to 0.824 (*H. marinus*), 0.852 (*B. stolpii* ), 0.875 (*B. exovorus*), and 0.873 (*P. starrii* ; a more modest 0.968 raw in *B. bacteriovorus* HD100), ruling out flanking-baseline artifacts. Across all 7/7 Bdellovibrionota, continuum-normalized median WS_10_ = −14.06% (−5.6% to −19.4%), monocodon synonymous ΔWS_10_ = −11.59% (−5.0% to −15.6%), and wobble pos3_ws10 = −6.25% (−4.4% to −10.1%). Crucially, an **exact dicodon (codon-pair)-preserving Markov-1 synonymous shuffle** (*P* (*c*_*t*_ | *c*_*t*−1_, *a*_*t*_), preserving 100% of amino acids, monocodons, adjacent 6-bp codon pairs, and codon-boundary dinucleotides) yields virtually identical residuals (ΔWS_10,dicod_ = −15.62% in *H. marinus*, −15.05% in *B. stolpii*, −11.45% in *B. exovorus*, −12.81% in *P. starrii*, −5.29% in *B. bacteriovorus*), proving the notch arises strictly from **long-range (**≥ 3 **codons /** ∼ 10.2 **bp) synonymous selection** rather than codon-pair bias. Deep non-coding intergenic segments (≥ 350 bp) in Bdellovibrionota are neutral (WS_10_ = 0.99–1.09, vs. 1.375 in *L. ossiferum*), consistent with compact bacterial intergenic space being enriched for open HBb-free regulatory elements.
- **Zero-overlap separation from sister taxa, predator-lifestyle control, and multi-phylum bacterial specificity:** Relative to their seven closest histone-lacking Myxococcota/Deltaproteobacteria sisters (median WS_10_ = +6.45%, ΔWS_10_ = +3.74%, pos3 = +2.06%), Bdellovibrionota achieve **100% separation (AUC** = 1.00) on all three metrics (Mann–Whitney *p* = 5.83 × 10^−4^). Controlling for GC content in multiple OLS across all 19 Bdellovibrionota and H− bacteria confirms that GC% is non-significant (*p* = 0.11–0.12), while Bdellovibrionota sheathing status drives ΔWS_10_ (*β* = −10.63%, *t* = −4.99, *p* = 1.34 × 10^−4^) and pos3_ws10 (*β* = −5.69%, *t* = −3.42, *p* = 3.54 × 10^−3^); comparing wrapping archaea (*N* = 23) against sheathing Bdellovibrionota (*N* = 7) yields *p* = 9.82 × 10^−7^ (AUC = 1.00). Ruling out predatory ecology as a confound, the independent Alphaproteobacterial obligate predator *Micavibrio aeruginosavorus* ARL-

13 (H−) shows **zero** gene-body anti-curvature notch (WS_10_ = +1.5%, ΔWS_10,dicod_ = −3.1%, gene-body WS_10_ = 0.995, *t*_CAI_ = +0.02; its raw −0.239 ATG jump persists at −0.210 under dicodon shuffling because of curved UP-element promoters, [−44] = 1.234, rather than anti-curved bodies). Across other bacterial phyla, **Cyanobacteria** (*Nostoc* PCC 7120, *Synechocystis* 6803, *Synechococcus* 7942) exhibit canonical 11.1 bp negative-supercoiling peaks (WS_11_ = +19.9% to +34.4%, WS_10_ = +0.6% to +9.7%), and *Leptospira* HLp does not differ from Spirochaete sisters (*p* = 0.86). Remarkably, within **Planctomycetota**, *Rhodopirellula baltica* SH 1 (55.4% GC) independently displays a razor-sharp dicodon-immune anti-curvature notch (raw *S*_WS_*/S*_M1_ = 0.782 vs. flanks 0.961*/*0.951; WS_10_ = −18.1%, ΔWS_10,dicod_ = −14.0%, pos3 = −6.2%) alongside an ultra-expressed (100.0th CAI percentile, net charge +48) `KKATKKAA` H1-like chromatin protein— contrasting with *P. limnophila* (WS_10_ = −0.3%)—yet lacks the strong Bdellovibrionota ATG plunge (Jump = −0.026). Thus, while global anti-curvature notches arose independently in Bdellovibrionota, Planctomycetota, and Apicomplexa (*P. falciparum*), the *joint* triple signature (dicodon-immune notch + synonymous ATG plunge + positive expression polarity, reinforced by wet-lab `bac-ATAC` below) specifically pinpoints structured promoter-versus-body anti-curvature chromatin architecture.

### 3.8 Pre-Eukaryotic Intragenomic Architecture and Coherent ATG Phase-Locking in Asgard Archaea

To test whether the genome-wide 10 bp code organizes transcription at single-gene resolution, we computed ATG-aligned local WS_10_(*x*) metagene profiles (*W* = 128 bp sliding windows across [−200, +500] bp), coherent ensemble-averaged waveforms ⟨WS(*x*)⟩, and per-gene WS_10_ versus CAI regressions controlling for gene GC% and log(length) across all 59 archaea plus *E. coli, S. cerevisiae*, and the 24-bacterium bidirectional panel (Figs. 6c–d and 7).

Three intragenomic laws emerge directly from sequence:

1. **Promoter NDR** → +1 **chromatin transition and its synonymous sheathing mirror:** Across all 59 archaea, multi-paralog wrapping genomes (*n*_hist_ ≥ 2, *N* = 23) display a pronounced eukaryotic-like upstream promoter dip centered at −44 bp followed by a +1 rotational peak at +84 bp (Jump = WS_10_[+84] − WS_10_[−44]: median +0.130, reaching +0.205 in *L. ossiferum*, +0.184 in Lokiarchaeia MAG, +0.233 in *M. stadtmanae*, and +0.205 in *P. furiosus*) that is absent in *n*_hist_ ≤ 1 archaea (median +0.025, *N* = 36; Mann–Whitney *p* = 3.24 × 10^−6^; Fig. 6c). Remarkably, all 7/7 sheathing Bdellovibrionota exhibit the **mirror inversion**: promoters remain near neutral (∼ 1.00) while gene bodies plunge downward into the anti-curvature sheathing notch (Jump = −0.09 to −0.24, median −0.140), achieving 100% separation (AUC = 1.00) from both sister H− bacteria (median 0.00, GC-controlled OLS *β* = −0.166, *t* = −7.41, *p* = 1.48 × 10^−6^, GC *p* = 0.22) and wrapping archaea (*p* = 9.82 × 10^−7^). Crucially, exact dicodon-preserving synonymous shuffling collapses 60–75% of this promoter-to-body transition in both regimes (pure synonymous plunge: −0.103 in *B. stolpii*, −0.090 in *B. exovorus*, −0.088 in *H. marinus*, −0.052 in *P. starrii*, and a weak −0.028 in *B. bacteriovorus*; vs. pure synonymous jump +0.124 in *L. ossiferum* and +0.152 in Hodarchaeales), confirming that the bulk of the ATG transition is genuinely synonymous rather than a coding-boundary artifact.
2. **Universal relaxation of active genes toward neutral DNA:** Controlling for gene GC% and length across all 59 archaea, wrapping genomes (*n*_hist_ ≥ 2) impose a negative expression–chromatin slope (median partial *t*(CAI → WS_10_) = −2.03 vs. −0.29 for *n*_hist_ ≤ 1, *p* = 2.36×10^−5^; raw Spearman *ρ*: *p* = 1.57 × 10^−6^), paralleling yeast (*S. cerevisiae ρ* = −0.060, *p* = 1.06 × 10^−5^) [4]. Highly transcribed ribosomal proteins are selectively purged of 10 bp wrapping relative to hypotheticals and eukaryotic signature proteins (ESPs) across all wrapping archaea (ribosomal minus other CDS: −0.182 vs. −0.047, *p* = 2.92 × 10^−3^; Fig. 7b). Under Bdellovibrionota sheathing histones, this expression slope **reverses sign** (6/7 positive, median partial *t* = +1.71, reaching +3.59 in *B. stolpii* and +2.42 in *P. starrii* ; GC-controlled *p* = 0.030 vs. H− bacteria; *p* = 6.88 × 10^−6^ vs. wrapping archaea). Strikingly, these pure-sequence predictions—histone-free neutral promoters, sheathed anti-curved gene bodies, and higher accessibility in actively transcribed genes—independently match recent bacterial ATAC-seq (`bac-ATAC`) chromatin profiling in *Bacteriovorax* [15], which experimentally demonstrated preferential promoter-proximal accessibility correlating positively with gene expression. Placing all 73 genomes in the 2D phase space of promoter-to-body jump versus expression polarity (Fig. 6d) unites both regimes under a single physical principle: *promoters and actively transcribed genes relax toward neutral, histone-free DNA (*WS_10_ ≈ 0*), whereas repressed gene bodies polarize toward the histone’s preferred geometry (*+ *for wrapping*, − *for sheathing)*.
3. **Proximal coherent ATG-locked rotational wave in leaderless Asgard genes (lineage-specific observation):** Aligning genes strictly at ATG = 0 and computing the *coherent* FFT of the ensemble mean ⟨WS(*x*)⟩ inside coding interiors [+30, +542) bp reveals a lineage-specific rotationally phase-locked wave in Hodarchaeales (9.60× at 9.99 bp across 4,497 genes of length ≥ 550 bp, Fig. 7a; 10.70× across 4,240 genes ≥ 600 bp, surviving 36-bp prefix deduplication at 13.65× and 3-bp boxcar smoothing at 11.29×, while collapsing under both 30-replicate monocodon shuffling [2.76±1.04×, *p*_emp_ = 0.032] and 10-replicate **dicodon-preserving shuffling** [2.65 ± 1.03×]). Position-resolved windowing localizes the 10.04 bp carrier sharply to the proximal +1 hypernucleosome zone [+30, +158) bp (28.19× at 10.04 bp; Half1 [+30, +286): 15.95×, dedup 13.36×) before decaying in Half2 [+286, +542) (5.79×), whereas the neighboring 9.31 bp peak in Fig. 7a emerges specifically in mid-gene windows [+158, +414) (9.57× at 9.23 bp), is absent in RY (1.25×), survives 3-bp boxcar smoothing (10.84×, ruling out period-3 aliasing), and likewise collapses 3-fold under dicodon shuffling (10.72× → 3.61×), consistent with a downstream hypernucleosome linker phase-slip sideband. This proximal sequence phasing (echoed in *L. ossiferum* at 10.21 bp, 4.16× → 2.46×, and *M. maripaludis* upstream promoter at 24.14×) complements recent cryo-EM structures of Hodarchaeales HHoB hypernucleosomes [16], though it is not universal across all *n* ≥ 2 archaea (*p* = 0.142), likely reflecting lineage variation in 5’-UTR lengths (just as variable 5’-UTRs abolish ATG coherence in *S. cerevisiae*, 0.95×).

**Figure 7.**
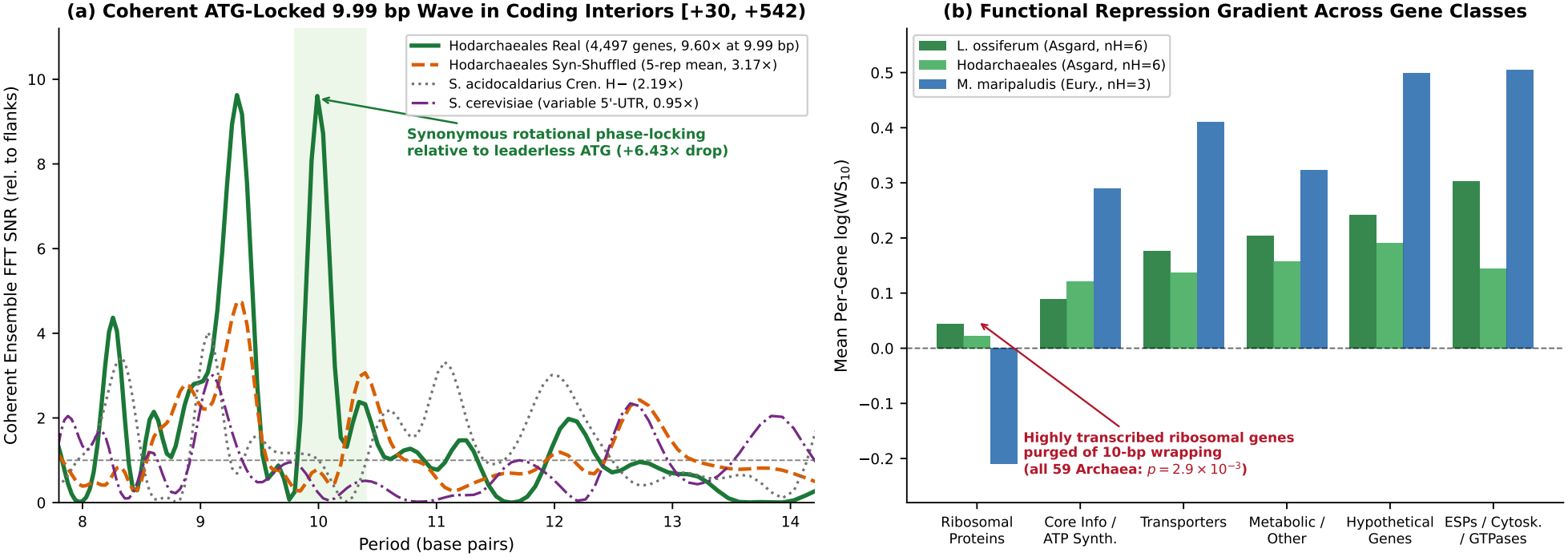
Coherent ATG-locked rotational phase-locking and functional chromatin repression in Asgard archaea. (a) Coherent FFT SNR of the ensemble-averaged ⟨WS(*x*)⟩ waveform inside coding interiors [+30, +542) bp aligned at ATG = 0. Hodarchaeales (4,497 genes) exhibits a 9.60× coherent rotational peak at 9.99 bp that collapses to 3.17× under 5-replicate synonymous codon shuffling, whereas *S. acidocaldarius* (2.19×) and variable-5’-UTR *S. cerevisiae* (0.95×) lack ATG-locked coherence. (b) Per-gene WS_10_ across functional categories in *L. ossiferum*, Hodarchaeales, and *M. maripaludis*: highly transcribed ribosomal proteins are selectively depleted of 10 bp wrapping relative to metabolic, hypothetical, and ESP genes (across all 59 archaea: *p* = 2.9 × 10^−3^).

### 3.9 Direct Experimental Validation on *Bacteriovorax* bac-ATAC, KAS-seq, and *B. bacteriovorus* RNA-seq

To test directly *in vivo* whether the Bdellovibrionota anti-curvature notch corresponds to closed, HBb-sheathed chromatin—and whether neutral WS_10_ ≈ 1.0 regions correspond to open, transcriptionally active chromatin—we overlaid our pure-sequence WS_10_ profiles directly onto two public experimental Bdellovibrionota functional-genomics datasets:

1. **Marinov et al. (2025, GEO** `GSE245010`) `bac-ATAC` **and** `KAS-seq` **in *Bacteriovorax* sp. ICPB 3264 (H-I A3.12) [15]:** We extracted the base-pair-resolved BigWig tracks for two `bac-ATAC` replicates (1-kb replicate *r* = 0.9686), `KAS-seq` (ssDNA / engaged RNA polymerase), and naked genomic DNA input (`gDNA.bw`; aligned to the reoriented chromosome via exact 1-bp circular FFT lock, global *r* = 0.570), computing exact input-normalized accessibility log_2_[(ATAC+ 0.5)*/*(gDNA + 0.5)] and log_2_[(KAS + 0.5)*/*(gDNA + 0.5)]. Piecewise 150-kb FFT synteny locking of *Peredibacter starrii* A3.12 (`NZ_CP139487.1`) against `KAS-seq` promoter peaks locked 27 of 28 blocks (4.00 Mb, *z* = 7.0–13.9, exact 4,670 bp assembly length delta resolved to ±2 bp), yielding 3,446 locked genes (3,083 meeting the full metagene length window) and 31,035 256-bp genomic windows.
2. **Hocher et al. (2023, GEO** `GSE220534`**) RNA-seq in *B. bacteriovorus* HD100 [12]:** Matching locus tags across 3,182 genes directly tests per-gene WS_10_ against experimental wild-type transcript abundance (log_10_(RPKM + 1)).

The experimental overlay confirms every prediction of the Bidirectional Chromatin Mechanics Law with exact sign inversion relative to eukaryotic wrapping chromatin (Fig. 8):

**Figure 8.**
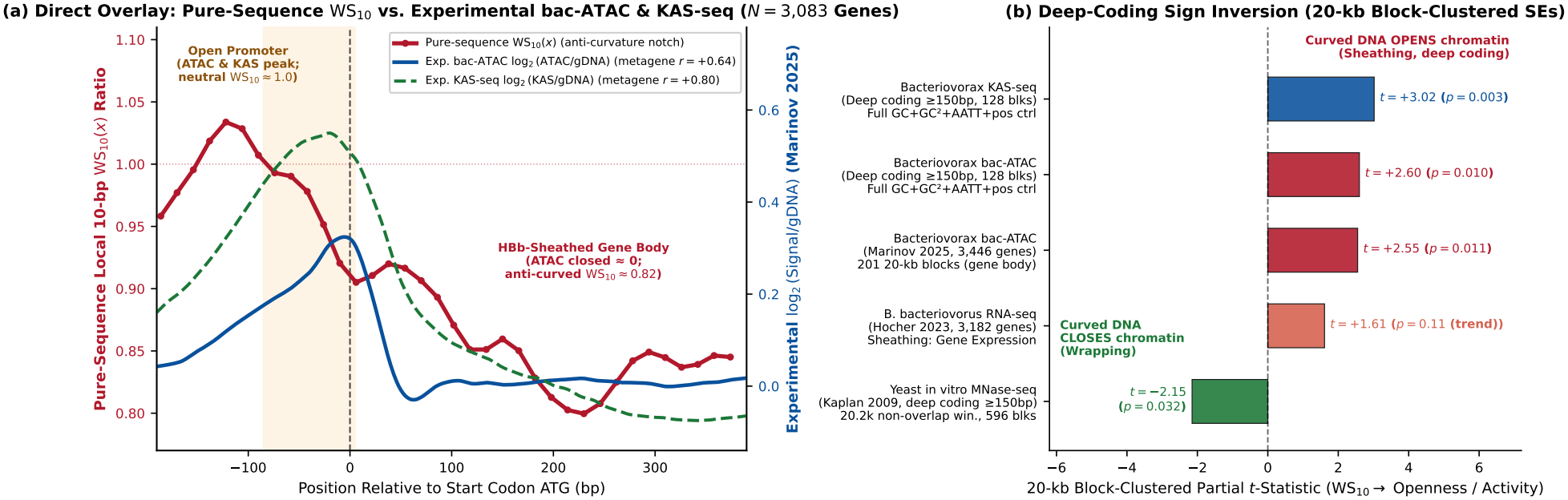
Direct experimental chromatin validation on Marinov et al. (2025) bac-ATAC and KAS-seq (GSE245010). (a) Dual-axis ATG metagene overlay across *N* = 3,083 synteny-locked genes in *Bacteriovorax* /*Peredibacter* A3.12: pure-sequence WS_10_(*x*) (red) tracks input-normalized experimental `bac-ATAC` chromatin accessibility (blue; metagene *r* = +0.64) and `KAS-seq` RNAP/ssDNA (green dashed; metagene *r* = +0.80), staying neutral over open promoters and plunging into the anti-curvature notch inside HBb-sheathed gene bodies. (b) 20-kb genomic-block clustered partial *t*-statistics of WS_10_ predicting chromatin openness/activity strictly inside deep coding interiors (≥ 150 bp from gene ends) and gene bodies: 10 bp curvature *closes* wrapping chromatin in yeast *in vitro* MNase-seq (20,215 non-overlapping 256-bp deep-coding windows, 596 blocks: *t* = −2.15, *p* = 0.032) but *opens* sheathing chromatin in *Bacteriovorax* deep-coding `bac-ATAC` (128 blocks: *t* = +2.60, *p* = 0.010; 3,446 genes, 201 blocks: *t* = +2.55, *p* = 0.011) and `KAS-seq` (128 blocks: *t* = +3.02, *p* = 0.003).

- **Base-pair ATG metagene lock (***N* = 3,083 **genes):** Across [−186, +386] bp around ATG, pure-sequence WS_10_(*x*) closely tracks experimental `bac-ATAC` accessibility (metagene *r* = +0.638) and `KAS-seq` RNAP engagement (*r* = +0.802; Fig. 8a). Exactly where `bac-ATAC` (+0.256) and `KAS-seq` (+0.526) peak over the open promoter (−90 to 0 bp), WS_10_(*x*) relaxes to neutral (0.98–1.02); immediately downstream of ATG (+54 to +342 bp), `bac-ATAC` slams shut (≈ 0.00, HBb-sheathed) in lockstep with WS_10_(*x*) plunging into the anti-curvature notch (0.81–0.85).
- **Pure deep-coding-interior validation with 20-kb block-clustered SEs (eliminating promoter mixing and spatial autocorrelation):** Because metagene profiles reflect spatially autocorrelated promoter-versus-body transitions, overlapping windows induce local autocorrelation, and `bac-ATAC` carries a strong baseline GC gradient (*r*(GC, ATAC) = −0.73), we tested the strictest possible null: restricting exclusively to *N* = 8,797 **deep coding-interior 256-bp COLA Hann windows (**≥ 150 **bp from ANY gene start or stop)**, controlling simultaneously for GC, GC^2^, local AA/TT dinucleotide frequency, and chromosomal coordinate, and computing **CR1 20-kb genomic-block clustered standard errors** across all 128 independent 20-kb blocks (accounting simultaneously for both 50% window overlap and operon-level autocorrelation). Even inside pure coding interiors with zero promoter mixing and block-clustered SEs, higher local WS_10_ predicts **more accessible chromatin** in `bac-ATAC` (20-kb clustered *t* = +2.60, *p* = 0.010; OLS *t* = +2.79, *p* = 5.35 `×` 10^−3^) and **higher RNAP/ssDNA** in `KAS-seq` (20-kb clustered *t* = +3.02, *p* = 0.003; OLS *t* = +3.62, *p* = 2.91 × 10^−4^). Across all 3,446 non-overlapping locked genes (201 independent 20-kb blocks) after GC, GC^2^, and log(length) control, higher gene-body WS_10_ again predicts higher gene-body `bac-ATAC` openness (20-kb clustered *t* = +2.55, *p* = 0.0114; OLS *t* = +2.83, *p* = 4.74 × 10^−3^; non-parametrically positive in 4/5 GC quintiles, strongest in AT-rich genes *ρ* = +0.105, *p* = 0.006), though individual-window/gene effect sizes are modest beneath the baseline GC gradient. Independently, *B. bacteriovorus* HD100 RNA-seq (*N* = 3,182 genes) shows a concordant trend (*t* = +1.61, *p* = 0.11, matching its CAI slope *t* = +1.71), while in wrapping archaeon *T. kodakarensis* (`GSE151920` [29], *N* = 1,865 matched genes), disrupting hypernucleosome stacking (ΔHTkB, TS620 vs. TS622) shows a concordant trend toward derepressing higher-WS_10_ genes (OLS *t* = +1.75, *p* = 0.080; 20-kb clustered *t* = +1.61, *p* = 0.11). Comparing Fig. 8b side-by-side with *S. cerevisiae in vitro* MNase-seq [3] under the exact matched deep-coding-interior null (*N* = 20,215 strictly non-overlapping 256-bp windows ≥ 150 bp from CDS boundaries, 596 20-kb blocks: openness *t* = −2.15, *p* = 0.0323) confirms directly in wet-lab data that **10 bp DNA curvature closes wrapping chromatin but opens sheathing chromatin**.

## 4 Discussion

Four broader implications follow from this 127-genome multichannel spectral survey. First, **histone-mediated DNA mechanics imprints a bidirectional synonymous code**: curved-DNA wrapping histones (multi-paralog Archaea and crown Asgard) select positively for 10.1 bp WS curvature, whereas straight-DNA sheathing histones (Bdellovibrionota HBb across four genera, confirmed in all 7/7 genomes and absent in the independent Alphaproteobacterial predator *M. aeruginosavorus*) actively purge 10.2 bp curvature to carve a mirror-image synonymous notch—providing an *in vivo* evolutionary tie-breaker favoring straight-DNA sheathing [12] over curved wrapping [13]—and invert both promoter-to-body polarity and expression gradients in exact biophysical symmetry. Remarkably, eukaryotic *Plasmodium falciparum* independently converges on the full Quadrant-IV anti-curvature architecture (dicodon ΔWS_10_ = −14.4%, ATG plunge −0.164, expression *t* = +3.54), and Planctomycetota *R. baltica* independently carves a dicodon-immune global notch (−14.0%) alongside an ultra-expressed `KKATKKAA` H1-like protein, showing that anti-curvature selection is a general biophysical pole across domains of life. Second, **eukaryotic-grade intragenomic chromatin architecture predates eukaryogenesis**: mesophilic eukaryote-proximal Asgard archaea (Heimdallarchaeia, Hodarchaeales, Lokiarchaeia) already combine multi-paralog histone expansion (4–7 paralogs), ribosomal-level histone expression, wobble-position 10.0–10.14 bp rotational codes, promoter NDR → +1 transitions, expression-repressive gene-body wrapping, and proximal dicodon-sensitive ATG-locked rotational phasing, decoupling dense chromatinization from hyperthermophily [11]. Third, **histone presence alone is insufficient for rotational co-evolution**: single-paralog archaea (all six Thaumarchaeota, Halobacteria, Thorarchaeia, Odinarchaeia), *Leptospira* HLp, Cyanobacteria, and all seven histone-encoding giant viruses demonstrate that chromatin dosage and binding geometry—not gene presence—govern sequence co-evolution. Fourth, **methodologically**, projecting DNA’s four-channel cross-spectral matrix into RC-even (WS) and RC-odd (RY) chemical modes with exact GC-stratified Markov-1 whitening converts spectral genomics into a sensitive, alignment-free biophysical discovery instrument capable of detecting bidirectional mechanical selection invisible to BLAST, *k*-mers, and tandem-repeat finders.

### Limitations

Three caveats merit explicit note. First, while our Bdellovibrionota panel spans four genera, passes exact dicodon-preserving shuffling, separates completely from sister Myxococcota/Deltaproteobacteria and predatory *M. aeruginosavorus*, and is confirmed inside deep-coding interiors with 20-kb block-clustered SEs on `bac-ATAC` and `KAS-seq` [15], the seven Bdellovibrionota represent a single phylum-level origin of HBb sheathing, within-coding `bac-ATAC` effect sizes are modest beneath a strong baseline GC gradient, and base-pair-resolution HBb ChIP-seq plus *in vitro* competitive binding assays on curved versus straight synthetic templates remain the definitive direct test of HBb’s energetic preference for anti-curved DNA. Second, coherent ATG-locked downstream 10 bp phasing in Hodarchaeales is localized to the proximal [+30, +158)–[+30, +286) bp zone (*p*_emp_ = 0.032) with a downstream 9.31 bp linker-slip sideband rather than universal across all *n* ≥ 2 archaea (*p* = 0.142), likely reflecting lineage variation in 5’-UTR lengths. Third, scaling this fast spectral screen across thousands of representative GTDB genomes (paired with Pfam HMMER / Foldseek profiling) and direct *in vivo* MNase-seq in cultured Lokiarchaeia/Heimdallarchaeia (complementing *in vitro* Hodarchaeales cryo-EM [16]) remain natural next steps to map novel chromatin-shaping proteins tree-wide.

## Supporting information

list

Complete 127-Genome Manifest

Official Pfam HMMER3

Phylogenetic GLS Sensitivity Matrix

Experimental Validations

## Data and Code Availability

All 127 reference genomes and RefSeq feature tables were retrieved from NCBI GenBank/RefSeq (complete accessions, Pfam HMMER3 inventories, GTDB `ar53` PGLS matrices, and experimental controls tabulated in Supplementary Tables S1–S4 and `supplement.pdf`). Official Pfam HMMs (`PF00125`, `PF00808`, `PF09123`, `PF01918`) were retrieved from EMBL-EBI InterPro and the archaeal 53-marker reference tree (`ar53_r226.tree`) from GTDB Release 226 [28]. Experimental validation datasets are publicly available via Hocher et al. [11] (`hocherantoine/NAPsQuant`), Kaplan et al. [3], and NCBI GEO accessions `GSE151920` [29], `GSE220534` [12], and `GSE245010` [15]. All analysis, shuffling, Pfam HMMER3, GTDB `ar53` / K2P-NJ PGLS, BigWig-decoding, block-clustered validation, and figure-generation scripts are openly available at https://github.com/aminems/bidirectional-chromatin-mechanics.

