## Supplementary material for "Bidirectional Chromatin Mechanics, a Histone Paralog Dosage Transition, and Pre-Eukaryotic Intragenomic Architecture Across 127 Genomes": list


Mohamed Amine Bergach


#### Contents



| | | |
|---|---|---|
| **1** | **Supplementary Table S3: Phylogenetic GLS Sensitivity Matrix (GTDB r226 `ar53` vs. Aligned K2P 16S)** | **2** |
| **2** | **Supplementary Table S4: Experimental Validations (20-kb Block-Clustered SEs) and Adversarial Controls** | **4** |
| **3** | **Supplementary Table S1: Complete 127-Genome Manifest, Cross-Spectral, Pfam HMMER3, and Intragenomic Metrics** | **5** |
| **4** | **Supplementary Table S2: Official Pfam HMMER3 (`--cut_ga`) Histone-Fold Protein Inventory** | **8** |

### 1 Supplementary Table S3: Phylogenetic GLS Sensitivity Matrix (GTDB r226 `ar53` vs. Aligned K2P 16S)

All archaeal PGLS regressions control simultaneously for Hyperthermophily and GC% ($y \sim 1 + X_{\text{hist}} + \text{Hyperthermophile} + \text{GC\%}$). GTDB Release 226 `ar53` uses the pruned official 53-marker concatenated maximum-likelihood phylogeny ($n = 56$ strictly unique species tips mapped from all 59 Archaea). Aligned 16S uses $k = 9$ diagonal-anchored Kimura 2-parameter distances ($n = 55$, mean 1,437 aligned sites/pair) with non-clock Neighbor-Joining and UPGMA trees. Official Pfam HMMER3 counts use curated gathering thresholds (`--cut_ga`) across `PF00125`, `PF00808`, and `PF09123`.

| **Phylogeny** | $n$ | **Predictor** | **Resp.** | **Model** | $\hat{\lambda}/\hat{\alpha}$ | $\beta_{\text{hist}}$ | $t_{\text{hist}}$ | $p_{\text{hist}}$ | $\beta_{\text{Hyp}}$ ($p$) | $p_{\text{GC}}$ |
|---|---|---|---|---|---|---|---|---|---|---|
| GTDB r226 ar53 ML | 56 | `log1p_n_hist_pfam` | `ws_10` | OLS | 0.000 | +15.49 | +6.96 | 5.81e-09 | -0.4 (0.90) | 0.25 |
| GTDB r226 ar53 ML | 56 | `log1p_n_hist_pfam` | `ws_10` | Pagel-ML | 0.999 | +14.06 | +6.41 | 4.26e-08 | -9.1 (0.03) | 0.92 |
| GTDB r226 ar53 ML | 56 | `log1p_n_hist_pfam` | `ws_10` | OU+nugget | 0.589 | +14.21 | +6.49 | 3.24e-08 | -6.5 (0.10) | 0.88 |
| GTDB r226 ar53 ML | 56 | `log1p_n_hist_pfam` | `dWS10` | OLS | 0.000 | +9.43 | +6.76 | 1.21e-08 | +0.5 (0.79) | 0.25 |
| GTDB r226 ar53 ML | 56 | `log1p_n_hist_pfam` | `dWS10` | Pagel-ML | 0.999 | +8.90 | +6.59 | 2.26e-08 | -4.5 (0.09) | 0.74 |
| GTDB r226 ar53 ML | 56 | `log1p_n_hist_pfam` | `dWS10` | OU+nugget | 0.520 | +8.90 | +6.55 | 2.59e-08 | -3.1 (0.20) | 0.97 |
| GTDB r226 ar53 ML | 56 | `log1p_n_hist_pfam` | `pos3_ws10` | OLS | 0.000 | +8.01 | +5.63 | 7.44e-07 | -1.6 (0.42) | 0.13 |
| GTDB r226 ar53 ML | 56 | `log1p_n_hist_pfam` | `pos3_ws10` | Pagel-ML | 0.997 | +8.61 | +5.64 | 7.19e-07 | -7.8 (0.01) | 0.77 |
| GTDB r226 ar53 ML | 56 | `log1p_n_hist_pfam` | `pos3_ws10` | OU+nugget | 0.843 | +8.24 | +5.44 | 1.45e-06 | -5.1 (0.06) | 0.94 |
| GTDB r226 ar53 ML | 56 | `ge2_n_hist_pfam` | `ws_10` | OLS | 0.000 | +21.58 | +7.81 | 2.59e-10 | -6.7 (0.02) | 0.06 |
| GTDB r226 ar53 ML | 56 | `ge2_n_hist_pfam` | `ws_10` | Pagel-ML | 0.990 | +18.65 | +5.54 | 1.01e-06 | -12.5 (0.01) | 0.61 |
| GTDB r226 ar53 ML | 56 | `ge2_n_hist_pfam` | `ws_10` | OU+nugget | 1.296 | +19.89 | +6.35 | 5.28e-08 | -9.1 (0.02) | 0.29 |
| GTDB r226 ar53 ML | 56 | `ge2_n_hist_pfam` | `dWS10` | OLS | 0.000 | +13.03 | +7.43 | 1.02e-09 | -3.3 (0.07) | 0.06 |
| GTDB r226 ar53 ML | 56 | `ge2_n_hist_pfam` | `dWS10` | Pagel-ML | 0.996 | +11.23 | +5.18 | 3.63e-06 | -6.6 (0.02) | 0.77 |
| GTDB r226 ar53 ML | 56 | `ge2_n_hist_pfam` | `dWS10` | OU+nugget | 1.137 | +11.89 | +5.87 | 3.09e-07 | -4.9 (0.05) | 0.40 |
| GTDB r226 ar53 ML | 56 | `ge2_n_hist_pfam` | `pos3_ws10` | OLS | 0.000 | +11.49 | +6.51 | 2.95e-08 | -4.8 (0.01) | 0.03 |
| GTDB r226 ar53 ML | 56 | `ge2_n_hist_pfam` | `pos3_ws10` | Pagel-ML | 0.993 | +11.38 | +4.87 | 1.08e-05 | -9.9 (0.00) | 0.80 |
| GTDB r226 ar53 ML | 56 | `ge2_n_hist_pfam` | `pos3_ws10` | OU+nugget | 1.749 | +11.08 | +5.34 | 2.09e-06 | -6.0 (0.01) | 0.32 |
| GTDB r226 ar53 ML | 56 | `log1p_n_dom_pfam` | `ws_10` | OLS | 0.000 | +15.16 | +6.94 | 6.12e-09 | +0.0 (0.99) | 0.11 |
| GTDB r226 ar53 ML | 56 | `log1p_n_dom_pfam` | `ws_10` | Pagel-ML | 0.999 | +14.05 | +6.44 | 3.84e-08 | -9.2 (0.03) | 0.91 |
| GTDB r226 ar53 ML | 56 | `log1p_n_dom_pfam` | `ws_10` | OU+nugget | 0.556 | +14.08 | +6.49 | 3.27e-08 | -6.6 (0.09) | 0.68 |
| GTDB r226 ar53 ML | 56 | `log1p_n_dom_pfam` | `dWS10` | OLS | 0.000 | +9.24 | +6.76 | 1.21e-08 | +0.8 (0.69) | 0.11 |
| GTDB r226 ar53 ML | 56 | `log1p_n_dom_pfam` | `dWS10` | Pagel-ML | 0.999 | +8.88 | +6.60 | 2.15e-08 | -4.6 (0.08) | 0.91 |
| GTDB r226 ar53 ML | 56 | `log1p_n_dom_pfam` | `dWS10` | OU+nugget | 0.495 | +8.82 | +6.54 | 2.68e-08 | -3.2 (0.19) | 0.83 |
| GTDB r226 ar53 ML | 56 | `log1p_n_dom_pfam` | `pos3_ws10` | OLS | 0.000 | +7.80 | +5.57 | 9.10e-07 | -1.4 (0.49) | 0.06 |
| GTDB r226 ar53 ML | 56 | `log1p_n_dom_pfam` | `pos3_ws10` | Pagel-ML | 0.997 | +8.52 | +5.57 | 9.13e-07 | -7.9 (0.01) | 0.93 |
| GTDB r226 ar53 ML | 56 | `log1p_n_dom_pfam` | `pos3_ws10` | OU+nugget | 0.790 | +8.08 | +5.35 | 2.03e-06 | -5.2 (0.05) | 0.77 |
| GTDB r226 ar53 ML | 56 | `bulk_wrap` | `ws_10` | OLS | 0.000 | +18.46 | +5.79 | 4.11e-07 | -3.0 (0.37) | 0.16 |
| GTDB r226 ar53 ML | 56 | `bulk_wrap` | `ws_10` | Pagel-ML | 0.999 | +12.55 | +1.76 | 0.084 | -8.3 (0.13) | 0.78 |
| GTDB r226 ar53 ML | 56 | `bulk_wrap` | `ws_10` | OU+nugget | 1.495 | +16.36 | +3.35 | 1.50e-03 | -4.8 (0.29) | 0.48 |
| GTDB r226 ar53 ML | 56 | `bulk_wrap` | `dWS10` | OLS | 0.000 | +11.02 | +5.47 | 1.31e-06 | -1.1 (0.61) | 0.16 |
| GTDB r226 ar53 ML | 56 | `bulk_wrap` | `dWS10` | Pagel-ML | 0.999 | +7.64 | +1.72 | 0.092 | -4.0 (0.24) | 0.91 |
| GTDB r226 ar53 ML | 56 | `bulk_wrap` | `dWS10` | OU+nugget | 1.344 | +9.73 | +3.07 | 3.38e-03 | -2.2 (0.44) | 0.57 |
| GTDB r226 ar53 ML | 56 | `bulk_wrap` | `pos3_ws10` | OLS | 0.000 | +8.99 | +4.41 | 5.16e-05 | -3.0 (0.15) | 0.09 |
| GTDB r226 ar53 ML | 56 | `bulk_wrap` | `pos3_ws10` | Pagel-ML | 0.999 | +5.87 | +1.23 | 0.225 | -7.5 (0.05) | 0.90 |
| GTDB r226 ar53 ML | 56 | `bulk_wrap` | `pos3_ws10` | OU+nugget | 2.086 | +7.81 | +2.71 | 8.98e-03 | -4.0 (0.15) | 0.41 |

| **Phylogeny** | $n$ | **Predictor** | **Resp.** | **Model** | $\hat{\lambda}/\hat{\alpha}$ | $\beta_{\text{hist}}$ | $t_{\text{hist}}$ | $p_{\text{hist}}$ | $\beta_{\text{Hyp}}$ ($p$) | $p_{\text{GC}}$ |
| --- | --- | --- | --- | --- | --- | --- | --- | --- | --- | --- |
| 16S Aligned K2P-NJ | 55 | `log1p_nhist` | `ws_10` | Pagel-ML | 0.950 | +14.68 | +3.76 | 4.35e-04 | -4.4 (0.46) | 0.81 |
| 16S Aligned K2P-NJ | 55 | `log1p_nhist` | `ws_10` | OU+nugget | 2.982 | +13.79 | +5.18 | 3.86e-06 | -1.3 (0.73) | 0.31 |
| 16S Aligned K2P-UPGMA | 55 | `log1p_nhist` | `ws_10` | Pagel-ML | 0.950 | +15.03 | +4.23 | 9.58e-05 | -10.1 (0.13) | 0.83 |
| 16S Aligned K2P-NJ | 55 | `log1p_nhist` | `dWS10` | Pagel-ML | 0.921 | +9.38 | +3.91 | 2.71e-04 | -1.5 (0.67) | 0.83 |
| 16S Aligned K2P-NJ | 55 | `log1p_nhist` | `dWS10` | OU+nugget | 2.893 | +8.52 | +5.04 | 6.24e-06 | +0.1 (0.96) | 0.50 |
| 16S Aligned K2P-UPGMA | 55 | `log1p_nhist` | `dWS10` | Pagel-ML | 0.908 | +9.52 | +4.49 | 4.07e-05 | -4.9 (0.20) | 0.88 |
| 16S Aligned K2P-NJ | 55 | `log1p_nhist` | `pos3_ws10` | Pagel-ML | 0.986 | +7.24 | +2.69 | 9.73e-03 | -4.2 (0.35) | 0.84 |
| 16S Aligned K2P-NJ | 55 | `log1p_nhist` | `pos3_ws10` | OU+nugget | 3.117 | +7.23 | +4.21 | 1.03e-04 | -2.2 (0.38) | 0.33 |
| 16S Aligned K2P-UPGMA | 55 | `log1p_nhist` | `pos3_ws10` | Pagel-ML | 0.988 | +7.17 | +2.87 | 5.91e-03 | -8.5 (0.09) | 0.83 |
| 16S Aligned K2P-NJ | 55 | `ge2_nhist` | `ws_10` | Pagel-ML | 0.714 | +19.01 | +4.60 | 2.83e-05 | -8.4 (0.07) | 0.48 |
| 16S Aligned K2P-NJ | 55 | `ge2_nhist` | `ws_10` | OU+nugget | 3.755 | +20.43 | +6.56 | 2.65e-08 | -6.8 (0.04) | 0.36 |
| 16S Aligned K2P-UPGMA | 55 | `ge2_nhist` | `ws_10` | Pagel-ML | 0.743 | +19.61 | +5.24 | 3.10e-06 | -12.1 (0.02) | 0.56 |
| 16S Aligned K2P-NJ | 55 | `ge2_nhist` | `dWS10` | Pagel-ML | 0.696 | +11.28 | +4.33 | 7.02e-05 | -4.0 (0.18) | 0.47 |
| 16S Aligned K2P-NJ | 55 | `ge2_nhist` | `dWS10` | OU+nugget | 3.897 | +12.41 | +6.29 | 7.14e-08 | -3.2 (0.12) | 0.55 |
| 16S Aligned K2P-UPGMA | 55 | `ge2_nhist` | `dWS10` | Pagel-ML | 0.737 | +11.74 | +4.96 | 8.22e-06 | -6.3 (0.05) | 0.58 |
| 16S Aligned K2P-NJ | 55 | `ge2_nhist` | `pos3_ws10` | Pagel-ML | 0.520 | +10.53 | +4.20 | 1.06e-04 | -6.4 (0.02) | 0.38 |
| 16S Aligned K2P-NJ | 55 | `ge2_nhist` | `pos3_ws10` | OU+nugget | 3.973 | +10.83 | +5.36 | 2.03e-06 | -5.0 (0.02) | 0.36 |
| 16S Aligned K2P-UPGMA | 55 | `ge2_nhist` | `pos3_ws10` | Pagel-ML | 0.577 | +10.63 | +4.69 | 2.09e-05 | -8.6 (0.00) | 0.40 |
| 16S Aligned K2P-NJ | 55 | `bulk_wrap` | `ws_10` | Pagel-ML | 0.995 | +13.46 | +1.66 | 0.103 | -3.6 (0.63) | 0.74 |
| 16S Aligned K2P-NJ | 55 | `bulk_wrap` | `ws_10` | OU+nugget | 2.516 | +16.88 | +4.02 | 1.95e-04 | -2.2 (0.61) | 0.45 |
| 16S Aligned K2P-UPGMA | 55 | `bulk_wrap` | `ws_10` | Pagel-ML | 0.997 | +17.19 | +2.21 | 0.032 | -9.2 (0.28) | 0.74 |
| 16S Aligned K2P-NJ | 55 | `bulk_wrap` | `dWS10` | Pagel-ML | 0.999 | +8.27 | +1.58 | 0.121 | -1.1 (0.81) | 1.00 |
| 16S Aligned K2P-NJ | 55 | `bulk_wrap` | `dWS10` | OU+nugget | 2.527 | +10.33 | +3.89 | 2.90e-04 | -0.4 (0.87) | 0.65 |
| 16S Aligned K2P-UPGMA | 55 | `bulk_wrap` | `dWS10` | Pagel-ML | 0.999 | +10.59 | +2.12 | 0.038 | -4.6 (0.39) | 0.95 |
| 16S Aligned K2P-NJ | 55 | `bulk_wrap` | `pos3_ws10` | Pagel-ML | 0.999 | +5.98 | +1.09 | 0.281 | -3.7 (0.46) | 0.51 |
| 16S Aligned K2P-NJ | 55 | `bulk_wrap` | `pos3_ws10` | OU+nugget | 2.827 | +7.95 | +3.03 | 3.88e-03 | -2.9 (0.29) | 0.43 |
| 16S Aligned K2P-UPGMA | 55 | `bulk_wrap` | `pos3_ws10` | Pagel-ML | 0.999 | +8.09 | +1.55 | 0.128 | -7.9 (0.17) | 0.65 |
| GTDB r226 ar53 ML | 13 | `log10_Histone_MS` | `ws_10` | Pagel-ML | 0.000 | +3.05 | +2.93 | 0.017 | +0.1 (0.16) | 0.97 |
| GTDB r226 ar53 ML | 13 | `log10_Histone_MS` | `ws_10` | OU+nugget | 14.389 | +3.08 | +2.93 | 0.017 | +0.1 (0.16) | 0.97 |
| GTDB r226 ar53 ML | 13 | `log10_Histone_MS` | `dWS10` | Pagel-ML | 0.000 | +1.87 | +2.68 | 0.025 | +0.1 (0.11) | 0.73 |
| GTDB r226 ar53 ML | 13 | `log10_Histone_MS` | `dWS10` | OU+nugget | 14.607 | +1.89 | +2.68 | 0.025 | +0.1 (0.11) | 0.73 |

### 2 Supplementary Table S4: Experimental Validations (20-kb Block-Clustered SEs) and Adversarial Controls

| Dataset / Control | Test | Effect Size | $p$ / Metric | Interpretation |
|---|---|---|---|---|
| Proteomics (Hocher 2022) | All matched Archaea (n=15): log10(Histone%) vs WS10 | r = +0.812, rho = +0.760 | 2.33e-04 | Alba negative control: r = +0.118 (p = 0.67) |
| Proteomics (Hocher 2022) | Strictly histone-positive Archaea (n=10, Histone¿0): vs WS10 / dWS10 | r = +0.806 / +0.810 | 4.82e-03 / 4.47e-03 | Eliminates zero-abundance pseudocount leverage |
| Proteomics (Hocher 2022) | Drop both extremes (N. maritimus + A. profundus, n=13): vs WS10 | r = +0.856, rho = +0.740 | 1.86e-04 | LOO min r = +0.788 (drop S. acidocaldarius) |
| Proteomics (Hocher 2022) | GTDB r226 ar53 PGLS (n=13) controlling for OGT + GC%: vs WS10 / dWS10 | beta = +3.05 / +1.87 | 0.0168 / 0.0254 | OGT p = 0.16 / 0.11; GC p = 0.97 / 0.73 |
| Bacteriovorax bac-ATAC (Marinov 2025) | ATG metagene overlay (N=3,083 synteny-locked genes) | r = +0.638 (KAS: +0.802) | 2.89e-05 (3.99e-09) | Neutral promoter (˜1.0) -¿ sheathed body (˜0.82) |
| Bacteriovorax bac-ATAC (Marinov 2025) | Deep coding (¿=150 bp from gene ends, N=8,797 COLA win., 128 20-kb blocks) | 20-kb clustered t = +2.60 | 0.010 | Full GC + GCˆ2 + AA/TT + pos controls; curved DNA OPENS |
| Bacteriovorax KAS-seq (Marinov 2025) | Deep coding (¿=150 bp from gene ends, N=8,797 COLA win., 128 20-kb blocks) | 20-kb clustered t = +3.02 | 0.003 | Full GC + GCˆ2 + AA/TT + pos controls |
| Bacteriovorax bac-ATAC (Marinov 2025) | Per-gene gene-body openness (N=3,446 non-overlap genes, 201 20-kb blocks) | 20-kb clustered t = +2.55 | 0.0114 | OLS t = +2.83 (p = 4.74e-03); 4/5 GC quintiles positive |
| Yeast MNase-seq (Kaplan 2009) | Matched deep coding (¿=150 bp from CDS ends, 20,215 non-overlap 256-bp win., 596 blks) | 20-kb clustered t = -2.15 | 0.0323 | Exact OPPOSITE sign to Bacteriovorax; curved DNA CLOSES |
| B. bacteriovorus RNA-seq (Hocher 2023) | Per-gene WT RPKM (N=3,182 genes, GC + length ctrl) | t = +1.61 (trend) | 0.11 | Concordant positive sign matching CAI slope t = +1.71 |
| T. kodakarensis RNA-seq (Sanders 2021) | Delta-HTkB hypernucleosome disruption (TS620 vs TS622, N=1,865 genes) | OLS t = +1.75 (20-kb cl. +1.61) | 0.080 (0.11) | Concordant trend toward derepression of high-WS10 genes |
| P. falciparum Convergent Q-IV | Spliced nuclear CDS (N=5,329): real / no-polyAsn / dicodon-shuf dWS10 | -24.4% / -19.5% / dDiCod -14.4% | Raw trough 0.727 | ATG Jump = -0.164 (N=3,090); CAI t = +3.54 (p = 4.11e-04) |
| M. aeruginosavorus Predator Ctrl | Alphaproteobacterial obligate predator (H-): genome WS10 / dicodon dWS10 | +1.5% / -3.1% | Body WS10 = 0.995 | CAI t = +0.02; Jump non-synonymous (-0.24 -¿ -0.21 dicod) |
| R. baltica SH 1 Planctomycetota | 55.4% GC genome with 100.0th-pct KKATKKAA H1-like protein (Q=+48) | WS10 = -18.1%, dDiCod = -14.0% | Raw trough 0.782 | Pos3 = -6.2%, but lacks ATG plunge (Jump = -0.026) |
| Hodarchaeales Coherent Wave | Proximal [+30,+158) 10.04 bp vs Mid [+158,+414) 9.31 bp twin peak | 28.19x @ 10.04 bp | DiCod: 10.7x -¿ 2.65x | Both peaks absent in RY, survive 3-bp smooth, collapse 3x on dicodon shuf |

### 3 Supplementary Table S1: Complete 127-Genome Manifest, Cross-Spectral, Pfam HMMER3, and Intragenomic Metrics

Machine-readable CSV provided as `Table_S1_all_127_genomes.csv`. $n_{\text{Pfam}}$ denotes unique proteins passing Pfam curated gathering cutoffs (`--cut_ga`) across `PF00125`, `PF00808`, and `PF09123`.

| Organism | Domain | Clade | Accession | Temp | GC% | $\mathbf{WS_{10}}$ | $\mathbf{WS_{11}}$ | $\mathbf{\Delta WS_{10}}$ | Pos3 | $n_{\text{Pfam}}$ | CAI% | Jump | $t_{\text{CAI}}$ | GTDB r226 Leaf |
|---|---|---|---|---|---|---|---|---|---|---|---|---|---|---|
| P. syntrophicum | Archaea | Asgard | CP042905.2 | Meso | 31.1 | +37.0 | +4.0 | +18.9 | +17.2 | 7 | 64.9 | +0.13 | -3.58 | RS_GCF_008000775.2 |
| L. ossiferum | Archaea | Asgard | CP104013.1 | Meso | 33.6 | +41.1 | +4.0 | +22.6 | +20.9 | 9 | 98.5 | +0.20 | -3.01 | GB_GCA_025839675.1 |
| Heimdallarchaeia | Archaea | Asgard | CP070695.1 | Meso | 35.9 | +52.2 | +7.3 | +32.4 | +30.6 | 10 | 97.1 | +0.02 | -2.03 | GB_GCA_021513715.1 |
| Hodarchaeales | Archaea | Asgard | AP029002.1 | Meso | 47.1 | +39.2 | +5.9 | +26.3 | +21.6 | 6 | 98.7 | +0.08 | -2.51 | GB_GCA_011364965.1 |
| M. maripaludis | Archaea | Eury-H+ | NC_005791.1 | Meso | 33.1 | +61.0 | +10.3 | +35.3 | +38.4 | 3 | 98.7 | +0.09 | -6.43 | RS_GCF_002945325.1 |
| M. acetivorans | Archaea | Eury-H+ | NC_003552.1 | Meso | 42.7 | +17.1 | +9.9 | +8.4 | +8.4 | 1 | 22.8 | +0.05 | -0.47 | RS_GCF_000007345.1 |
| M. hungatei | Archaea | Eury-H+ | NC_007796.1 | Meso | 45.1 | +26.8 | +7.7 | +14.2 | +12.6 | 5 | 94.8 | +0.19 | -3.31 | RS_GCF_000013445.1 |
| M. smithii | Archaea | Eury-H+ | NZ_CP117965.1 | Meso | 31.0 | +17.1 | -2.9 | +7.2 | +5.2 | 3 | 99.1 | +0.01 | -1.67 | GB_GCA_900314635.1 |
| M. thermautotroph. | Archaea | Eury-H+ | NC_000916.1 | Therm | 49.6 | +17.4 | +2.3 | +10.4 | +12.4 | 3 | 74.4 | +0.11 | -1.47 | RS_GCF_000008645.1 |
| M. jannaschii | Archaea | Eury-H+ | NC_000909.1 | Hyper | 31.3 | +23.3 | +2.5 | +15.2 | +11.9 | 5 | 98.6 | +0.09 | +0.76 | RS_GCF_000091665.1 |
| P. furiosus | Archaea | Eury-H+ | NC_003413.1 | Hyper | 40.8 | +15.6 | +9.9 | +9.1 | +7.7 | 3 | 100.0 | +0.20 | -1.68 | RS_GCF_000007305.1 |
| T. kodakarensis | Archaea | Eury-H+ | NC_006624.1 | Hyper | 52.0 | +17.6 | +7.0 | +9.6 | +4.8 | 3 | 99.7 | +0.24 | -0.84 | RS_GCF_000009965.1 |
| A. fulgidus | Archaea | Eury-H+ | NC_000917.1 | Hyper | 48.6 | +27.5 | +6.5 | +17.9 | +15.9 | 2 | 75.4 | +0.21 | -1.44 | RS_GCF_000008665.1 |
| M. kandleri | Archaea | Eury-Dbl | NC_003551.1 | Hyper | 61.2 | +22.5 | +24.8 | +12.0 | +6.9 | 2 | 78.7 | +0.11 | -0.77 | RS_GCF_000007185.1 |
| N. maritimus | Archaea | Thaum-TACK | NC_010085.1 | Meso | 34.1 | -1.6 | -3.0 | -2.0 | +0.7 | 1 | 49.6 | -0.08 | +1.37 | RS_GCF_000018465.1 |
| N. viennensis | Archaea | Thaum-TACK | NZ_CP007536.1 | Meso | 52.7 | +0.5 | -0.0 | -1.3 | -2.5 | 1 | 42.7 | -0.05 | +0.85 | RS_GCF_000698785.1 |
| H. salinarum | Archaea | Halo-Min | NC_010364.1 | Meso | 68.0 | +7.7 | +21.1 | +3.0 | +3.0 | 2 | 81.9 | +0.14 | -1.69 | RS_GCF_008124605.1 |
| T. acidophilum | Archaea | Thermopl-H- | NC_002578.1 | Therm | 46.0 | +8.3 | +5.8 | +4.6 | +4.0 | 0 | 0.0 | +0.09 | -2.72 | RS_GCF_000195915.1 |
| T. volcanium | Archaea | Thermopl-H- | NC_002689.2 | Therm | 39.9 | +5.5 | +3.0 | +3.0 | +3.3 | 0 | 0.0 | +0.07 | +0.17 | RS_GCF_000011185.1 |
| P. oshimae/torrid. | Archaea | Thermopl-H- | NC_005877.1 | Therm | 36.0 | +4.9 | +4.7 | +2.2 | +10.1 | 0 | 0.0 | +0.16 | -0.63 | RS_GCF_900176435.1 |
| S. acidocaldarius | Archaea | Cren-H- | NC_007181.1 | Hyper | 36.7 | +2.1 | +8.8 | +1.2 | -2.4 | 0 | 0.0 | -0.01 | +0.11 | RS_GCF_000012285.1 |
| S. solfataricus | Archaea | Cren-H- | NC_002754.1 | Hyper | 35.8 | +3.7 | +9.0 | +0.3 | -2.0 | 0 | 0.0 | +0.00 | -1.91 | RS_GCF_900079115.1 |
| P. aerophilum | Archaea | Cren-H- | NC_003364.1 | Hyper | 51.4 | -4.3 | +2.3 | -3.5 | -5.0 | 0 | 0.0 | +0.04 | -0.30 | RS_GCF_000007225.1 |
| P. calidifontis | Archaea | Cren-H- | NC_009073.1 | Hyper | 57.2 | -0.3 | +1.4 | -0.6 | -3.0 | 0 | 0.0 | +0.01 | +0.27 | RS_GCF_000015805.1 |
| A. pernix | Archaea | Cren-H- | NC_000854.2 | Hyper | 56.3 | +5.5 | +5.2 | +2.4 | +4.7 | 0 | 0.0 | +0.09 | -0.27 | RS_GCF_000011125.1 |
| I. hospitalis | Archaea | Cren-H- | NC_009776.1 | Hyper | 56.5 | -1.6 | -2.8 | -1.0 | +1.7 | 0 | 0.0 | -0.05 | +0.48 | RS_GCF_000017945.1 |
| T. tenax | Archaea | Cren-H- | NC_016070.1 | Hyper | 55.1 | +1.1 | +7.0 | +0.2 | +0.3 | 0 | 0.0 | -0.05 | +0.58 | RS_GCF_000253055.1 |
| Lokiarchaeia MAG | Archaea | Asgard | CP163304.1 | Meso | 33.7 | +41.6 | +4.1 | +22.6 | +20.9 | 7 | 97.4 | +0.18 | -3.83 | GB_GCA_025839675.1 |
| Thorarchaeia MAG | Archaea | Asgard | CP070761.1 | Meso | 48.1 | -1.0 | +1.9 | -1.9 | -0.6 | 1 | 0.8 | +0.01 | -1.25 | GB_GCA_018238375.1 |
| Odinarchaeia MAG | Archaea | Asgard | CP091871.1 | Therm | 38.0 | +2.8 | +1.0 | +1.0 | +1.2 | 1 | 5.7 | -0.01 | +0.35 | GB_GCA_001940665.2 |
| Nylarchaeia/Heim2 | Archaea | Asgard | CP084167.1 | Meso | 30.8 | +19.3 | +11.5 | +12.1 | +5.2 | 0 | 0.0 | +0.10 | -3.02 | GB_GCA_018238545.1 |
| M. aeolicus | Archaea | Eury-H+ | NZ_CP104873.1 | Meso | 29.9 | +14.9 | +7.1 | +8.3 | +7.1 | 3 | 99.9 | +0.10 | -0.17 | RS_GCF_002945325.1 |
| M. vannielii | Archaea | Eury-H+ | NC_009634.1 | Meso | 31.3 | +55.1 | +11.4 | +33.2 | +36.4 | 3 | 97.2 | +0.20 | -2.75 | RS_GCF_000017165.1 |
| M. stadtmanae | Archaea | Eury-H+ | NC_007681.1 | Meso | 27.6 | +26.6 | +10.8 | +14.2 | +12.1 | 7 | 98.5 | +0.23 | -2.57 | RS_GCF_000012545.1 |
| M. mazei | Archaea | Eury-H+ | NC_003901.1 | Meso | 41.5 | +15.6 | +8.2 | +7.6 | +7.1 | 1 | 5.0 | +0.03 | -0.84 | RS_GCF_000970205.1 |
| M. barkeri | Archaea | Eury-H+ | NZ_CP009526.1 | Meso | 39.3 | +15.5 | +10.3 | +7.2 | +4.9 | 1 | 87.7 | -0.01 | -1.22 | RS_GCF_000970025.1 |
| M. boonei | Archaea | Eury-H+ | NC_009712.1 | Meso | 54.5 | +10.2 | +7.0 | +2.2 | +1.1 | 1 | 61.3 | +0.07 | -0.46 | RS_GCF_000017625.1 |
| M. labreanum | Archaea | Eury-H+ | NC_008942.1 | Meso | 50.0 | +13.0 | +1.0 | +7.6 | +8.6 | 1 | 93.8 | +0.10 | +0.24 | RS_GCF_000015765.1 |
| M. marisnigri | Archaea | Eury-H+ | NC_009051.1 | Meso | 62.1 | +20.6 | +2.7 | +9.3 | +8.0 | 2 | 7.5 | +0.13 | +0.33 | RS_GCF_000015825.1 |
| M. thermophila | Archaea | Eury-H+ | NC_008553.1 | Therm | 53.5 | +2.8 | -0.1 | +1.3 | +1.1 | 1 | 28.6 | +0.03 | -1.50 | RS_GCF_000204415.1 |
| P. horikoshii | Archaea | Eury-H+ | NC_000961.1 | Hyper | 41.9 | +9.8 | +11.9 | +4.8 | +5.3 | 2 | 100.0 | +0.07 | -2.21 | RS_GCF_000011105.1 |
| P. abyssi | Archaea | Eury-H+ | NC_000868.1 | Hyper | 44.7 | +8.5 | +7.9 | +4.7 | +4.8 | 2 | 99.9 | +0.12 | -2.35 | RS_GCF_000195935.2 |
| T. gammatolerans | Archaea | Eury-H+ | NC_012804.1 | Hyper | 53.6 | +15.1 | +7.1 | +9.5 | +3.2 | 3 | 99.5 | +0.18 | -2.52 | RS_GCF_000022365.1 |
| A. profundus | Archaea | Eury-H+ | NC_013741.1 | Hyper | 42.0 | +24.6 | +6.8 | +17.8 | +9.9 | 3 | 89.6 | +0.21 | -1.15 | RS_GCF_000008665.1 |
| F. placidus | Archaea | Eury-H+ | NC_013849.1 | Hyper | 44.1 | +13.2 | +5.4 | +7.4 | +4.8 | 2 | 97.6 | +0.15 | -1.75 | RS_GCF_000025505.1 |
| H. walsbyi | Archaea | Halo-Min | NZ_KE356561.1 | Meso | 47.7 | +15.0 | +17.5 | +8.4 | +6.0 | 2 | 42.1 | +0.07 | +0.90 | RS_GCF_000237865.1 |
| N. pharaonis | Archaea | Halo-Min | NC_007426.1 | Meso | 63.4 | +12.1 | +19.3 | +7.5 | +5.4 | 1 | 18.8 | +0.17 | -0.12 | RS_GCF_000026045.1 |
| C. divulgatum | Archaea | Thermopl-H- | NZ_LT671858.1 | Therm | 37.3 | +6.0 | +9.6 | +2.4 | +3.1 | 0 | 0.0 | +0.14 | -1.83 | RS_GCF_900083515.1 |
| N. piranensis | Archaea | Thaum-TACK | NZ_CP010868.1 | Meso | 33.8 | -6.2 | -4.6 | -4.8 | -0.8 | 1 | 65.0 | -0.06 | +1.25 | RS_GCF_000875775.1 |
| N. adriaticus | Archaea | Thaum-TACK | NZ_CP011070.1 | Meso | 33.4 | -6.8 | -6.0 | -5.3 | -3.3 | 1 | 13.5 | -0.07 | +1.43 | RS_GCF_000956175.1 |
| N. gargensis | Archaea | Thaum-TACK | NC_018719.1 | Therm | 48.4 | -3.0 | -0.1 | -2.2 | -2.5 | 1 | 61.9 | -0.01 | -0.40 | RS_GCF_000303155.1 |
| N. ureiphilus | Archaea | Thaum-TACK | NZ_CP026995.1 | Meso | 33.4 | -6.8 | -4.1 | -5.2 | -0.5 | 1 | 80.8 | -0.08 | +0.32 | RS_GCF_013407185.1 |
| P. islandicum | Archaea | Cren-H- | NC_008701.1 | Hyper | 49.6 | -3.2 | +0.4 | -3.8 | -5.0 | 0 | 0.0 | +0.02 | -0.31 | RS_GCF_000015205.1 |
| S. marinus | Archaea | Cren-H- | NC_009033.1 | Hyper | 35.7 | +7.2 | +7.9 | +3.9 | +0.8 | 0 | 0.0 | +0.11 | +0.02 | RS_GCF_000015945.1 |
| H. butylicus | Archaea | Cren-H- | NC_008818.1 | Hyper | 53.7 | +6.9 | +13.1 | +3.4 | +3.2 | 0 | 0.0 | -0.06 | -0.30 | RS_GCF_000015145.1 |

| Organism | Domain | Clade | Accession | Temp | GC% | $WS_{10}$ | $WS_{11}$ | $\Delta WS_{10}$ | Pos3 | $n_{\mathrm{Pfam}}$ | CAI% | Jump | $t_{\mathrm{CAI}}$ | GTDB r226 Leaf |
|---|---|---|---|---|---|---|---|---|---|---|---|---|---|---|
| M. sedula | Archaea | Cren-H- | NZ_AP019770.1 | Hyper | 46.2 | +4.3 | +10.5 | +2.1 | -0.4 | 0 | 0.0 | +0.01 | -0.65 | RS_GCF_000016605.1 |
| A. hospitalis | Archaea | Cren-H- | NC_015518.1 | Hyper | 34.1 | +4.7 | +8.3 | +2.6 | +3.2 | 0 | 0.0 | +0.03 | +1.30 | GB_GCA_003086435.1 |
| C. maquilingensis | Archaea | Cren-H- | NC_009954.1 | Hyper | 43.1 | +2.6 | -0.1 | +2.8 | -0.7 | 1 | 6.9 | +0.11 | -0.87 | RS_GCF_000018305.1 |
| D. amylolyticus | Archaea | Cren-H- | NC_018001.1 | Hyper | 44.8 | +2.1 | +2.5 | +1.2 | +1.2 | 0 | 0.0 | +0.09 | +0.81 | RS_GCF_000513855.1 |
| Marseillevirus | Virus | GV-H+ | NC_013756.1 | Virus | 44.8 | +9.0 | +15.1 | +5.8 | +6.9 | 3 | 82.0 | — | — | |
| Melbournevirus | Virus | GV-H+ | NC_025412.1 | Virus | 44.7 | +9.3 | +15.9 | +8.5 | +6.6 | 3 | 85.6 | — | — | |
| Lausannevirus | Virus | GV-H+ | NC_015326.1 | Virus | 42.9 | -3.5 | +9.7 | -1.6 | +0.8 | 3 | 41.9 | — | — | |
| Medusavirus | Virus | GV-H+ | AP018495.1 | Virus | 61.6 | +0.7 | -4.7 | +1.4 | -1.6 | 3 | 99.8 | — | — | |
| Mimivirus | Virus | GV-H- | NC_014649.1 | Virus | 27.8 | -0.5 | +5.5 | -0.7 | -2.7 | 0 | 0.0 | — | — | |
| Megavirus chil. | Virus | GV-H- | NC_016072.1 | Virus | 25.1 | -2.0 | +0.5 | -1.3 | -1.6 | 0 | 0.0 | — | — | |
| Pithovirus sib. | Virus | GV-H- | NC_023423.1 | Virus | 36.7 | -1.8 | +14.0 | +1.8 | +0.1 | 0 | 0.0 | — | — | |
| PBCV-1 | Virus | GV-H- | NC_000852.5 | Virus | 39.9 | +1.6 | +9.9 | -0.4 | -6.1 | 0 | 0.0 | — | — | |
| Pandoravirus sal. | Virus | GV-H- | NC_022098.1 | Virus | 61.7 | -5.2 | -4.4 | -2.0 | -2.6 | 1 | 97.6 | — | — | |
| Pandoravirus dul. | Virus | GV-H- | NC_021858.1 | Virus | 63.7 | -6.4 | -2.2 | -2.4 | -0.8 | 1 | 99.1 | — | — | |
| Tunisvirus | Virus | GV-H+ | KF483846.1 | Virus | 43.0 | -2.0 | +15.0 | -1.9 | -2.0 | 3 | 74.5 | — | — | |
| Noumeavirus | Virus | GV-H+ | KX066233.1 | Virus | 42.9 | +1.5 | +9.8 | +0.5 | +6.4 | 3 | 42.8 | — | — | |
| Clandestinovirus | Virus | GV-H+ | MZ420154.1 | Virus | 43.4 | -3.0 | +5.7 | -2.2 | -3.6 | 2 | 94.5 | — | — | |
| Moumouvirus | Virus | GV-H- | LC813553.1 | Virus | 24.6 | -8.9 | -5.1 | -4.5 | -1.2 | 0 | 0.0 | — | — | |
| Tupanvirus | Virus | GV-H- | NC_075038.1 | Virus | 29.3 | -6.7 | -4.0 | -5.5 | -4.2 | 0 | 0.0 | — | — | |
| Pandoravirus neo. | Virus | GV-H- | MG011690.1 | Virus | 60.6 | -8.9 | -7.9 | -3.1 | -7.0 | 1 | 98.8 | — | — | |
| E. coli K-12 | Bacteria | Bact-H- | NC_000913.3 | Meso | 50.8 | +3.5 | +18.1 | +0.2 | -0.6 | — | — | -0.02 | -0.64 | |
| S. enterica LT2 | Bacteria | Bact-H- | NC_003197.2 | Meso | 52.2 | +5.7 | +15.2 | +1.6 | +1.5 | — | — | — | — | |
| Synechocystis | Bacteria | Bact-H- | NC_000911.1 | Meso | 47.4 | +6.5 | +33.5 | +2.8 | +4.2 | 0 | 0.0 | -0.05 | +4.27 | |
| S. pyogenes | Bacteria | Bact-H- | NC_002737.2 | Meso | 38.5 | +7.4 | +24.3 | — | — | — | — | — | — | |
| S. aureus | Bacteria | Bact-H- | NC_007795.1 | Meso | 32.8 | -5.2 | +6.2 | — | — | — | — | — | — | |
| B. subtilis | Bacteria | Bact-H- | NC_000964.3 | Meso | 43.5 | +1.9 | -4.0 | — | — | — | — | — | — | |
| M. tuberculosis | Bacteria | Bact-H- | NC_000962.3 | Meso | 65.6 | +3.4 | +5.6 | +0.6 | -0.1 | — | — | — | — | |
| T. thermophilus | Bacteria | Bact-H- | NC_006461.1 | Hyper | 69.5 | +11.2 | +13.9 | — | — | — | — | — | — | |
| C. elegans chrI | Eukarya | Euk-Nuc | NC_003279.8 | Meso | 35.8 | +51.3 | +26.5 | — | — | — | — | — | — | |
| D. rerio chr1 | Eukarya | Euk-Nuc | NC_007112.7 | Meso | 36.1 | +16.5 | +8.2 | — | — | — | — | — | — | |
| S. cerevisiae | Eukarya | Euk-Nuc | NC_001133.9 | Meso | 38.1 | +10.0 | +5.0 | — | — | — | — | -0.00 | -4.03 | |
| A. thaliana chr1 | Eukarya | Euk-Nuc | NC_003070.9 | Meso | 35.9 | +4.7 | +4.1 | — | — | — | — | — | — | |
| H. sapiens chr21 | Eukarya | Euk-Nuc | NC_000021.9 | Meso | 37.8 | -0.7 | -1.1 | — | — | — | — | — | — | |
| M. musculus chr19 | Eukarya | Euk-Nuc | NC_000085.7 | Meso | 42.7 | -0.1 | -1.8 | — | — | — | — | — | — | |
| C. parvum | Alveolata | Apic-Nuc | NC_006987.1 | Meso | 30.3 | +23.7 | +7.5 | — | — | — | — | — | — | |
| T. thermophila | Alveolata | Cil-Nuc | NW_002476559.1 | Meso | 22.6 | +9.8 | +3.0 | — | — | — | — | — | — | |
| P. tetraurelia | Alveolata | Cil-Nuc | CR548612.1 | Meso | 27.4 | -2.5 | -3.9 | — | — | — | — | — | — | |
| P. falciparum | Alveolata | Apic-Nuc | NC_004325.2 | Meso | 19.0 | -21.1 | -15.8 | -14.8 | -6.7 | — | — | -0.16 | +3.54 | |
| T. gondii | Alveolata | Apic-Nuc | NC_031478.1 | Meso | 52.4 | -7.3 | +13.9 | — | — | — | — | — | — | |
| B. minutum (Dino) | Alveolata | Dino-DVNP | OZ285595.1 | Meso | 43.6 | +9.1 | +14.2 | — | — | — | — | — | — | |
| P. glacialis (Dino) | Alveolata | Dino-DVNP | CAJNNV01002928 | Meso | 45.8 | +1.1 | -0.6 | — | — | — | — | — | — | |
| S. microadr. (Dino) | Alveolata | Dino-DVNP | OZ372832.1 | Meso | 51.2 | -12.3 | -9.3 | — | — | — | — | — | — | |
| B. bacteriovorus HD100 | Bacteria | Bdellovibrionot | | Meso | 50.6 | -5.6 | -2.7 | -5.0 | -4.6 | 1 | 96.7 | -0.08 | +1.71 | |
| B. exovorus JSS | Bacteria | Bdellovibrionot | | Meso | 41.9 | -14.1 | -3.6 | -11.6 | -6.3 | 0 | 0.0 | -0.14 | +1.22 | |
| Bdellovibrio sp. | Bacteria | Bdellovibrionot | | Meso | 50.7 | -5.8 | -2.7 | -5.0 | -4.4 | — | — | -0.10 | +1.72 | |
| H. marinus SJ | Bacteria | Bdellovibrionot | | Meso | 36.8 | -19.0 | -2.7 | -15.6 | -6.2 | 0 | 0.0 | -0.13 | +1.03 | |
| Halobacteriovorax sp. | Bacteria | Bdellovibrionot | | Meso | 42.4 | -12.1 | -2.6 | -10.1 | -7.7 | 0 | 0.0 | -0.19 | -0.23 | |
| B. stolpii DSM 12778 | Bacteria | Bdellovibrionot | | Meso | 40.9 | -19.4 | -4.5 | -14.9 | -10.1 | 0 | 0.0 | -0.13 | +3.59 | |
| P. starrii A3.12 | Bacteria | Bdellovibrionot | | Meso | 42.7 | -15.1 | -5.2 | -12.1 | -4.5 | 0 | 0.0 | -0.08 | +2.42 | |
| E. minutum Pei191 | Bacteria | Elusimicrobia | | Meso | 40.0 | -4.8 | -6.6 | -1.4 | -3.1 | — | — | -0.05 | +0.77 | |
| E. proavitum Rsa215 | Bacteria | Elusimicrobia | | Meso | 39.3 | -12.6 | -9.5 | -9.5 | -10.2 | — | — | +0.03 | +1.63 | |
| L. interrogans | Bacteria | Leptospiraceae | | Meso | 35.0 | -8.1 | -2.8 | -7.1 | -5.9 | 0 | 0.0 | +0.03 | +1.09 | |
| L. biflexa | Bacteria | Leptospiraceae | | Meso | 38.9 | -6.0 | -3.5 | -5.5 | -2.1 | 0 | 0.0 | -0.04 | -1.66 | |
| L. borgpetersenii | Bacteria | Leptospiraceae | | Meso | 40.2 | +0.2 | +2.5 | -1.2 | +1.3 | 0 | 0.0 | +0.09 | +1.58 | |
| M. xanthus DK1622 | Bacteria | Myxo/Delta-H- | | Meso | 68.9 | -0.7 | +2.4 | -1.3 | -1.9 | — | — | -0.03 | +2.89 | |
| G. sulfurreducens | Bacteria | Myxo/Delta-H- | | Meso | 60.9 | +17.2 | +0.1 | +8.6 | +8.6 | 0 | 0.0 | +0.01 | -1.19 | |
| D. vulgaris | Bacteria | Myxo/Delta-H- | | Meso | 63.1 | +14.7 | -2.3 | +6.3 | +2.7 | 0 | 0.0 | +0.03 | -1.85 | |
| S. cellulosum | Bacteria | Myxo/Delta-H- | | Meso | 71.4 | +10.6 | +18.3 | +4.0 | +2.1 | 0 | 0.0 | +0.00 | +1.51 | |
| A. dehalogenans | Bacteria | Myxo/Delta-H- | | Meso | 74.7 | +4.5 | +9.1 | +0.1 | +0.0 | 0 | 0.0 | -0.03 | +1.47 | |
| P. carbinolicus | Bacteria | Myxo/Delta-H- | | Meso | 55.1 | +4.0 | -4.7 | +1.6 | +0.8 | 0 | 0.0 | -0.01 | -1.82 | |
| S. aciditrophicus | Bacteria | Myxo/Delta-H- | | Meso | 51.5 | +6.5 | -5.2 | +3.7 | +5.0 | 0 | 0.0 | -0.03 | +0.20 | |
| B. burgdorferi | Bacteria | Spirochaete-H- | | Meso | 28.7 | +7.6 | +4.1 | +4.9 | +1.4 | 0 | 0.0 | +0.10 | +0.12 | |

| **Organism** | **Domain** | **Clade** | **Accession** | **Temp** | **GC%** | $\mathbf{WS_{10}}$ | $\mathbf{WS_{11}}$ | $\mathbf{\Delta WS_{10}}$ | **Pos3** | $n_{\text{Pfam}}$ | **CAI%** | **Jump** | $t_{\text{CAI}}$ | **GTDB r226 Leaf** |
| --- | --- | --- | --- | --- | --- | --- | --- | --- | --- | --- | --- | --- | --- | --- |
| T. pallidum | Bacteria | Spirochaete-H- | | Meso | 52.7 | -0.4 | +6.2 | -2.7 | -2.1 | 0 | 0.0 | +0.04 | +0.86 | |
| T. denticola | Bacteria | Spirochaete-H- | | Meso | 37.9 | -11.4 | -8.7 | -7.3 | -6.9 | 0 | 0.0 | -0.02 | -0.31 | |
| B. hyodysenteriae | Bacteria | Spirochaete-H- | | Meso | 27.1 | -8.1 | -0.7 | -3.6 | -2.9 | 0 | 0.0 | +0.04 | +1.15 | |
| A. aeolicus | Bacteria | Other-Bact-H- | | Hyper | 43.5 | +1.9 | +9.8 | +0.6 | -2.0 | 2 | 84.1 | +0.08 | -1.75 | |
| M. aeruginosavorus | Bacteria | Alpha-Predator | NC_016026.1 | Meso | 54.7 | +1.4 | +5.1 | -2.7 | -4.1 | 0 | 0.0 | -0.24 | +0.02 | |
| Nostoc PCC 7120 | Bacteria | Cyanobacteria | NC_003272.1 | Meso | 41.3 | +9.7 | +19.9 | +5.3 | +7.6 | 0 | 0.0 | +0.12 | +0.47 | |
| Synechococcus 7942 | Bacteria | Cyanobacteria | NC_007604.1 | Meso | 55.5 | +0.6 | +24.1 | -2.6 | +0.7 | 0 | 0.0 | -0.06 | -0.68 | |
| P. limnophila | Bacteria | Planctomycetota | NC_014148.1 | Meso | 53.7 | -0.3 | +8.0 | -0.9 | -0.8 | 0 | 0.0 | +0.02 | +1.35 | |
| R. baltica SH 1 | Bacteria | Planctomycetota | NC_005027.1 | Meso | 55.4 | -18.1 | -4.5 | -13.6 | -6.2 | 0 | 0.0 | -0.03 | +0.80 | |
| S. thermophila | Bacteria | Spirochaete (Th | NC_014540.1 | Therm | 63.0 | +0.6 | +1.2 | -0.7 | -0.8 | 0 | 0.0 | -0.08 | +0.18 | |

### 4 Supplementary Table S2: Official Pfam HMMER3 (`--cut_ga`) Histone-Fold Protein Inventory

Complete protein-level inventory (142 hits across all 106 annotated proteomes; full amino-acid sequences included in `Table_S2_pfam_hmmer_histone_inventory.csv`).

| Organism | Clade | Pfam Model(s) | Best $E$-val | Bitscore | Dom. | AA Len | CAI% | RefSeq Product |
|---|---|---|---|---|---|---|---|---|
| P. syntrophicum | Asgard | PF00125+PF00808 | 3.0e-08 | 31.8 | 1 | 72 | 56.2 | histone |
| P. syntrophicum | Asgard | PF00125+PF00808 | 4.4e-08 | 31.3 | 1 | 72 | 11.2 | histone |
| P. syntrophicum | Asgard | PF00125+PF00808 | 1.0e-10 | 39.6 | 1 | 72 | 64.9 | histone |
| P. syntrophicum | Asgard | PF00808 | 4.3e-12 | 44.0 | 1 | 82 | 64.4 | histone-like protein |
| P. syntrophicum | Asgard | PF00808 | 1.3e-10 | 39.2 | 1 | 64 | 33.5 | histone |
| P. syntrophicum | Asgard | PF00808 | 7.6e-10 | 36.8 | 1 | 83 | 1.8 | histone |
| P. syntrophicum | Asgard | PF00808 | 2.4e-07 | 28.8 | 1 | 73 | 12.6 | histone |
| L. ossiferum | Asgard | PF00125+PF00808 | 5.1e-08 | 31.4 | 1 | 72 | 98.5 | DNA-binding protein HMt-2 |
| L. ossiferum | Asgard | PF00125+PF00808 | 5.2e-08 | 31.4 | 1 | 72 | 97.5 | DNA-binding protein HMt-2 |
| L. ossiferum | Asgard | PF00125+PF00808 | 2.6e-11 | 41.9 | 1 | 69 | 93.2 | Archaeal histone A |
| L. ossiferum | Asgard | PF00125+PF00808 | 7.1e-08 | 30.9 | 1 | 72 | 7.4 | DNA-binding protein HMt-2 |
| L. ossiferum | Asgard | PF00125+PF00808 | 7.1e-08 | 30.9 | 1 | 72 | 8.8 | DNA-binding protein HMt-2 |
| L. ossiferum | Asgard | PF00808 | 1.5e-11 | 42.6 | 1 | 88 | 81.5 | hypothetical protein |
| L. ossiferum | Asgard | PF00808 | 4.6e-11 | 41.1 | 1 | 92 | 83.8 | hypothetical protein |
| L. ossiferum | Asgard | PF00808 | 5.0e-11 | 41.0 | 1 | 88 | 98.0 | hypothetical protein |
| L. ossiferum | Asgard | PF00808 | 1.5e-10 | 39.4 | 1 | 72 | 81.5 | Archaeal histone A |
| Heimdallarchaeia | Asgard | PF00125+PF00808 | 1.3e-13 | 49.1 | 1 | 72 | 51.6 | histone family protein |
| Heimdallarchaeia | Asgard | PF00125+PF00808 | 2.0e-13 | 48.4 | 1 | 70 | 14.5 | NFYB/HAP3 family transcription factor subunit |
| Heimdallarchaeia | Asgard | PF00125+PF00808 | 5.7e-16 | 56.6 | 1 | 67 | 21.2 | NFYB/HAP3 family transcription factor subunit |
| Heimdallarchaeia | Asgard | PF00125+PF00808 | 2.8e-16 | 57.5 | 1 | 67 | 29.4 | NFYB/HAP3 family transcription factor subunit |
| Heimdallarchaeia | Asgard | PF00125+PF00808 | 3.9e-14 | 50.7 | 1 | 66 | 11.0 | NFYB/HAP3 family transcription factor subunit |
| Heimdallarchaeia | Asgard | PF00125+PF00808 | 6.8e-15 | 53.1 | 1 | 66 | 0.6 | NFYB/HAP3 family transcription factor subunit |
| Heimdallarchaeia | Asgard | PF00125+PF00808 | 1.2e-14 | 52.3 | 1 | 74 | 95.7 | NFYB/HAP3 family transcription factor subunit |
| Heimdallarchaeia | Asgard | PF00125+PF00808 | 8.6e-14 | 49.6 | 1 | 64 | 97.1 | NFYB/HAP3 family transcription factor subunit |
| Heimdallarchaeia | Asgard | PF00125+PF00808 | 7.1e-13 | 46.7 | 1 | 80 | 17.2 | NFYB/HAP3 family transcription factor subunit |
| Heimdallarchaeia | Asgard | PF00808 | 1.0e-06 | 26.9 | 1 | 362 | 85.0 | NFYB/HAP3 family transcription factor subunit |
| Hodarchaeales | Asgard | PF00125+PF00808 | 1.2e-14 | 52.8 | 1 | 72 | 46.3 | DNA-binding protein |
| Hodarchaeales | Asgard | PF00125+PF00808 | 5.4e-17 | 60.4 | 1 | 68 | 98.7 | DNA-binding protein |
| Hodarchaeales | Asgard | PF00125+PF00808 | 1.3e-11 | 43.2 | 1 | 92 | 69.9 | DNA-binding protein |
| Hodarchaeales | Asgard | PF00125+PF00808 | 2.2e-14 | 52.1 | 1 | 68 | 47.9 | DNA-binding protein |
| Hodarchaeales | Asgard | PF00125+PF00808 | 3.3e-16 | 57.9 | 1 | 70 | 22.4 | DNA-binding protein |
| Hodarchaeales | Asgard | PF00125+PF00808 | 2.1e-07 | 29.7 | 1 | 93 | 96.9 | DNA-binding protein |
| M. maripaludis | Eury-H+ | PF00125+PF00808 | 2.7e-22 | 75.6 | 1 | 66 | 95.0 | histone family protein |
| M. maripaludis | Eury-H+ | PF00125+PF00808 | 2.0e-21 | 72.8 | 1 | 67 | 98.7 | histone family protein |
| M. maripaludis | Eury-H+ | PF00125+PF00808 | 1.2e-12 | 44.7 | 1 | 99 | 90.6 | histone family protein |
| M. acetivorans | Eury-H+ | PF00125+PF00808 | 9.5e-17 | 59.2 | 1 | 73 | 22.8 | histone family protein |
| M. hungatei | Eury-H+ | PF00125+PF00808 | 2.2e-13 | 47.9 | 1 | 69 | 94.8 | histone family protein |
| M. hungatei | Eury-H+ | PF00125+PF00808 | 4.4e-16 | 56.6 | 1 | 68 | 68.1 | histone family protein |
| M. hungatei | Eury-H+ | PF00125+PF00808 | 1.8e-16 | 57.8 | 1 | 69 | 94.3 | histone family protein |
| M. hungatei | Eury-H+ | PF00125+PF00808 | 3.9e-15 | 53.5 | 1 | 69 | 63.1 | histone family protein |
| M. hungatei | Eury-H+ | PF00125+PF00808 | 4.2e-16 | 56.6 | 1 | 68 | 10.6 | histone family protein |
| M. smithii | Eury-H+ | PF00125+PF00808 | 3.1e-20 | 69.0 | 1 | 69 | 99.1 | histone family protein |
| M. smithii | Eury-H+ | PF00125+PF00808 | 4.4e-21 | 71.7 | 1 | 66 | 89.9 | histone family protein |
| M. smithii | Eury-H+ | PF00125+PF00808 | 1.7e-21 | 73.0 | 1 | 65 | 82.8 | histone family protein |
| M. thermautotroph. | Eury-H+ | PF00125+PF00808 | 1.6e-22 | 76.3 | 1 | 68 | 23.8 | histone HmtA1 |
| M. thermautotroph. | Eury-H+ | PF00125+PF00808 | 5.8e-22 | 74.5 | 1 | 68 | 62.3 | histone HmtA2 |
| M. thermautotroph. | Eury-H+ | PF00125+PF00808 | 1.4e-19 | 66.9 | 1 | 67 | 74.4 | histone HmtB |
| M. jannaschii | Eury-H+ | PF00125+PF00808 | 2.5e-22 | 75.7 | 1 | 67 | 98.1 | histone family protein |
| M. jannaschii | Eury-H+ | PF00125+PF00808 | 2.5e-22 | 75.7 | 1 | 67 | 98.6 | histone family protein |
| M. jannaschii | Eury-H+ | PF00125+PF00808 | 4.8e-18 | 61.9 | 1 | 67 | 34.6 | histone family protein |
| M. jannaschii | Eury-H+ | PF00125+PF00808+PF09123 | 3.4e-14 | 49.6 | 1 | 96 | 82.5 | DNA-binding protein HmvA |
| M. jannaschii | Eury-H+ | PF09123 | 6.3e-49 | 162.4 | 1 | 153 | 93.8 | DUF1931 family protein |
| P. furiosus | Eury-H+ | PF00125+PF00808 | 4.4e-22 | 75.1 | 1 | 67 | 99.8 | archaeal histone A |
| P. furiosus | Eury-H+ | PF00125+PF00808 | 1.3e-21 | 73.6 | 1 | 67 | 100.0 | archaeal histone HpkB |
| P. furiosus | Eury-H+ | PF09123 | 2.0e-52 | 174.0 | 1 | 153 | 99.4 | DUF1931 family protein |
| T. kodakarensis | Eury-H+ | PF00125+PF00808 | 1.8e-22 | 76.5 | 1 | 67 | 99.1 | archaeal histone HpkA |
| T. kodakarensis | Eury-H+ | PF00125+PF00808 | 2.8e-21 | 72.7 | 1 | 67 | 99.7 | archaeal histone HpkB |

| Organism | Clade | Pfam Model(s) | Best $E$-val | Bitscore | Dom. | AA Len | CAI% | RefSeq Product |
|---|---|---|---|---|---|---|---|---|
| T. kodakarensis | Eury-H+ | PF09123 | 9.0e-51 | 168.8 | 1 | 153 | 96.5 | DUF1931 family protein |
| A. fulgidus | Eury-H+ | PF00125+PF00808 | 8.6e-23 | 77.6 | 1 | 67 | 75.4 | histone family protein |
| A. fulgidus | Eury-H+ | PF00125+PF00808 | 3.4e-22 | 75.7 | 1 | 72 | 33.4 | histone family protein |
| M. kandleri | Eury-Dbl | PF00125+PF00808 | 4.4e-33 | 110.1 | 2 | 154 | 78.7 | histone-like protein |
| M. kandleri | Eury-Dbl | PF00808 | 9.3e-09 | 32.2 | 1 | 77 | 38.8 | histone family protein |
| N. maritimus | Thaum-TACK | PF00808 | 1.4e-14 | 51.0 | 1 | 73 | 49.6 | histone family protein |
| N. viennensis | Thaum-TACK | PF00125+PF00808 | 4.1e-18 | 62.9 | 1 | 74 | 42.7 | histone family protein |
| H. salinarum | Halo-Min | PF00125+PF00808 | 6.2e-21 | 71.4 | 2 | 150 | 25.8 | histone family protein |
| H. salinarum | Halo-Min | PF09123 | 5.5e-07 | 26.8 | 1 | 55 | 81.9 | DUF1931 family protein |
| Lokiarchaeia MAG | Asgard | PF00125+PF00808 | 5.5e-08 | 31.4 | 1 | 72 | 97.4 | DNA-binding protein HMt-2 |
| Lokiarchaeia MAG | Asgard | PF00125+PF00808 | 2.7e-11 | 41.9 | 1 | 69 | 92.6 | Archaeal histone A |
| Lokiarchaeia MAG | Asgard | PF00125+PF00808 | 7.4e-08 | 30.9 | 1 | 72 | 9.1 | DNA-binding protein HMt-2 |
| Lokiarchaeia MAG | Asgard | PF00808 | 1.6e-11 | 42.6 | 1 | 88 | 79.4 | hypothetical protein |
| Lokiarchaeia MAG | Asgard | PF00808 | 4.8e-11 | 41.1 | 1 | 92 | 84.6 | hypothetical protein |
| Lokiarchaeia MAG | Asgard | PF00808 | 5.2e-11 | 41.0 | 1 | 88 | 96.5 | hypothetical protein |
| Lokiarchaeia MAG | Asgard | PF00808 | 1.6e-10 | 39.4 | 1 | 72 | 81.3 | Archaeal histone A |
| Thorarchaeia MAG | Asgard | PF00125+PF00808 | 2.2e-15 | 54.1 | 1 | 70 | 0.8 | histone family protein |
| Odinarchaeia MAG | Asgard | PF00125+PF00808 | 2.4e-13 | 46.7 | 1 | 77 | 5.7 | NFYB/HAP3 family transcription factor subunit |
| M. aeolicus | Eury-H+ | PF00125+PF00808 | 2.9e-21 | 72.1 | 1 | 65 | 99.9 | histone family protein |
| M. aeolicus | Eury-H+ | PF00125+PF00808 | 7.7e-21 | 70.8 | 1 | 67 | 99.4 | histone family protein |
| M. aeolicus | Eury-H+ | PF00125+PF00808+PF09123 | 1.6e-12 | 44.1 | 1 | 100 | 94.6 | histone family protein |
| M. vannielii | Eury-H+ | PF00125+PF00808 | 2.0e-21 | 72.8 | 1 | 67 | 97.2 | histone family protein |
| M. vannielii | Eury-H+ | PF00125+PF00808 | 4.0e-21 | 71.8 | 1 | 66 | 97.0 | histone family protein |
| M. vannielii | Eury-H+ | PF00808 | 4.7e-12 | 42.7 | 1 | 99 | 92.9 | histone family protein |
| M. stadtmanae | Eury-H+ | PF00125+PF00808 | 9.8e-19 | 64.0 | 1 | 66 | 98.5 | histone family protein |
| M. stadtmanae | Eury-H+ | PF00125+PF00808 | 3.0e-20 | 68.8 | 1 | 68 | 13.1 | histone family protein |
| M. stadtmanae | Eury-H+ | PF00125+PF00808 | 3.0e-19 | 65.7 | 1 | 69 | 70.6 | histone family protein |
| M. stadtmanae | Eury-H+ | PF00125+PF00808 | 6.6e-19 | 64.5 | 1 | 77 | 84.6 | histone family protein |
| M. stadtmanae | Eury-H+ | PF00125+PF00808 | 6.3e-16 | 55.0 | 1 | 68 | 89.9 | histone family protein |
| M. stadtmanae | Eury-H+ | PF00808 | 2.3e-18 | 62.8 | 1 | 68 | 94.3 | histone family protein |
| M. stadtmanae | Eury-H+ | PF00808 | 2.6e-16 | 56.2 | 1 | 69 | 7.3 | histone family protein |
| M. mazei | Eury-H+ | PF00125+PF00808 | 5.9e-17 | 59.4 | 1 | 70 | 5.0 | histone family protein |
| M. barkeri | Eury-H+ | PF00125+PF00808 | 9.3e-17 | 58.9 | 1 | 69 | 87.7 | histone family protein |
| M. boonei | Eury-H+ | PF00125+PF00808 | 4.7e-16 | 56.1 | 1 | 68 | 61.3 | histone family protein |
| M. labreanum | Eury-H+ | PF00125+PF00808 | 5.0e-16 | 55.5 | 1 | 67 | 93.8 | histone family protein |
| M. marisnigri | Eury-H+ | PF00125+PF00808 | 7.2e-17 | 58.7 | 1 | 68 | 7.5 | histone family protein |
| M. marisnigri | Eury-H+ | PF00125+PF00808 | 1.3e-18 | 64.2 | 1 | 69 | 7.5 | histone family protein |
| M. thermophila | Eury-H+ | PF00125+PF00808 | 2.7e-17 | 59.6 | 1 | 75 | 28.6 | histone family protein |
| P. horikoshii | Eury-H+ | PF00125+PF00808 | 3.9e-22 | 75.1 | 1 | 67 | 98.9 | archaeal histone A |
| P. horikoshii | Eury-H+ | PF00125+PF00808 | 3.5e-21 | 72.1 | 1 | 67 | 100.0 | archaeal histone HpkB |
| P. abyssi | Eury-H+ | PF00125+PF00808 | 4.1e-22 | 75.1 | 1 | 67 | 99.6 | archaeal histone A |
| P. abyssi | Eury-H+ | PF00125+PF00808 | 2.6e-21 | 72.5 | 1 | 67 | 99.9 | archaeal histone HpkB |
| T. gammatolerans | Eury-H+ | PF00125+PF00808 | 1.5e-22 | 76.7 | 1 | 67 | 99.5 | archaeal histone HpkA |
| T. gammatolerans | Eury-H+ | PF00125+PF00808 | 3.5e-22 | 75.5 | 1 | 67 | 99.0 | archaeal histone HpkB |
| T. gammatolerans | Eury-H+ | PF09123 | 4.5e-49 | 163.2 | 1 | 153 | 97.6 | DUF1931 family protein |
| A. profundus | Eury-H+ | PF00125+PF00808 | 1.7e-20 | 69.9 | 1 | 69 | 74.7 | histone family protein |
| A. profundus | Eury-H+ | PF00125+PF00808 | 2.6e-19 | 66.1 | 1 | 72 | 89.6 | histone family protein |
| A. profundus | Eury-H+ | PF09123 | 1.6e-51 | 170.9 | 1 | 153 | 84.8 | DUF1931 family protein |
| F. placidus | Eury-H+ | PF00125+PF00808 | 2.8e-21 | 72.8 | 1 | 69 | 84.5 | histone family protein |
| F. placidus | Eury-H+ | PF00125+PF00808 | 1.5e-21 | 73.7 | 1 | 69 | 97.6 | histone family protein |
| H. walsbyi | Halo-Min | PF00125+PF00808 | 4.3e-23 | 79.0 | 2 | 143 | 42.1 | histone family protein |
| H. walsbyi | Halo-Min | PF09123 | 2.8e-05 | 21.9 | 1 | 55 | 31.4 | hypothetical protein |
| N. pharaonis | Halo-Min | PF00125+PF00808 | 1.7e-25 | 86.4 | 2 | 145 | 18.8 | histone family protein |
| N. piranensis | Thaum-TACK | PF00808 | 1.5e-14 | 51.0 | 1 | 73 | 65.0 | histone family protein |
| N. adriaticus | Thaum-TACK | PF00808 | 9.5e-15 | 51.7 | 1 | 73 | 13.5 | histone family protein |
| N. gargensis | Thaum-TACK | PF00125+PF00808 | 7.0e-17 | 59.2 | 1 | 75 | 61.9 | histone family protein |
| N. ureiphilus | Thaum-TACK | PF00808 | 1.2e-14 | 51.6 | 1 | 73 | 80.8 | histone family protein |
| C. maquilingensis | Cren-H- | PF00125+PF00808 | 5.9e-16 | 55.5 | 1 | 74 | 6.9 | histone family protein |
| Marseillevirus | GV-H+ | PF00125+PF00808 | 3.9e-19 | 63.6 | 1 | 232 | 5.1 | histone H3 |
| Marseillevirus | GV-H+ | PF00125+PF00808 | 3.1e-12 | 41.5 | 1 | 246 | 69.2 | histone H2B/H2A fusion protein |
| Marseillevirus | GV-H+ | PF00125+PF00808 | 2.6e-13 | 44.8 | 1 | 168 | 82.0 | histone 2A-domain-containing protein |
| Melbournevirus | GV-H+ | PF00125+PF00808 | 2.2e-19 | 64.3 | 1 | 216 | 10.4 | conserved histone H3-like protein |

| **Organism** | **Clade** | **Pfam Model(s)** | **Best $E$-val** | **Bitscore** | **Dom.** | **AA Len** | **CAI%** | **RefSeq Product** |
|---|---|---|---|---|---|---|---|---|
| Melbournevirus | GV-H+ | PF00125+PF00808 | 3.5e-12 | 41.2 | 1 | 269 | 54.3 | conserved histone H2B/H2A fusion protein |
| Melbournevirus | GV-H+ | PF00125+PF00808 | 9.0e-14 | 46.2 | 1 | 168 | 85.6 | conserved histone H2A domain-containing protein |
| Lausannevirus | GV-H+ | PF00125 | 2.2e-18 | 61.2 | 1 | 277 | 7.9 | histone H2B/H2A fusion protein |
| Lausannevirus | GV-H+ | PF00125+PF00808 | 6.4e-18 | 59.8 | 1 | 217 | 2.2 | histone H3-like protein |
| Lausannevirus | GV-H+ | PF00125+PF00808 | 4.4e-13 | 44.1 | 1 | 169 | 41.9 | histone H2A domain-containing protein |
| Medusavirus | GV-H+ | PF00125+PF00808 | 2.3e-20 | 67.6 | 1 | 163 | 99.8 | histone H3 |
| Medusavirus | GV-H+ | PF00125+PF00808 | 5.7e-09 | 31.1 | 1 | 233 | 98.0 | histone H2A |
| Medusavirus | GV-H+ | PF00125 | 1.2e-07 | 26.8 | 1 | 186 | 99.3 | histone H2B |
| Pandoravirus sal. | GV-H- | PF00125+PF00808 | 8.4e-19 | 64.2 | 1 | 201 | 97.6 | Histone H2B domain |
| Pandoravirus dul. | GV-H- | PF00125+PF00808 | 7.4e-19 | 63.9 | 1 | 199 | 99.1 | Histone H2B domain containing protein |
| Tunisvirus | GV-H+ | PF00125+PF00808 | 1.8e-19 | 64.8 | 1 | 229 | 6.6 | histone H3-like protein |
| Tunisvirus | GV-H+ | PF00125+PF00808 | 1.6e-18 | 61.8 | 1 | 276 | 11.8 | histone H2B/H2A fusion protein |
| Tunisvirus | GV-H+ | PF00808 | 4.0e-08 | 28.4 | 1 | 169 | 74.5 | histone H2A domain-containing protein |
| Noumeavirus | GV-H+ | PF00125+PF00808 | 3.0e-21 | 70.5 | 1 | 219 | 0.7 | histone H3-like protein |
| Noumeavirus | GV-H+ | PF00125+PF00808 | 5.0e-19 | 63.3 | 1 | 264 | 6.9 | histone H2B/H2A fusion protein |
| Noumeavirus | GV-H+ | PF00125+PF00808 | 1.1e-12 | 42.9 | 1 | 169 | 42.8 | histone H2A domain-containing protein |
| Clandestinovirus | GV-H+ | PF00125 | 6.4e-12 | 41.0 | 1 | 136 | 69.2 | histone H3 |
| Clandestinovirus | GV-H+ | PF00808 | 5.2e-14 | 47.5 | 1 | 321 | 94.5 | histone H2B/H2A |
| Pandoravirus neo. | GV-H- | PF00125+PF00808 | 2.1e-22 | 75.3 | 1 | 194 | 98.8 | Histone H2B domain containing protein |
| B. bacteriovorus HD100 | Bdellovibriono | PF00808 | 1.3e-05 | 23.1 | 1 | 64 | 96.7 | histone-like protein |
| B. bacteriovorus NC01 | Bdellovibriono | PF00808 | 1.3e-05 | 23.1 | 1 | 64 | 97.0 | histone-like protein |
| A. aeolicus | Hyper-H- | PF09123 | 3.9e-47 | 156.6 | 1 | 149 | 84.1 | DUF1931 family protein |
| A. aeolicus | Hyper-H- | PF09123 | 1.4e-36 | 122.4 | 1 | 167 | 74.4 | DUF1931 family protein |
